# A largely predictable resistance landscape for SARS-CoV-2 main protease

**DOI:** 10.64898/2026.12.04.771429

**Authors:** Julia M. Flynn, Gily S. Nachum, Daniel N.A. Bolon

## Abstract

Antiviral resistance evolves through the accumulation of multiple mutations, yet most studies measure mutations individually, limiting our ability to predict resistance trajectories. Here, we systematically mapped the effects of pairwise mutation combinations on resistance to nirmatrelvir in the SARS-CoV-2 main protease (M^pro^). Using a library of 4,178 double mutants derived from 95 substitutions affecting protease activity and/or drug susceptibility, we quantified enzyme function and drug tolerance using a high-throughput reporter assay. Sign epistasis was rare: mutations that increased or decreased activity or drug tolerance generally retained those effects across diverse genetic backgrounds. Consequently, the phenotypes of most double mutants were largely predictable from the properties of their constituent substitutions. Variants combining high activity and high drug tolerance were dominated by trajectories involving E166V, whereas highly resistant variants lacking E166V were uncommon and arose through rare synergistic interactions. These results reveal an unexpectedly predictable evolutionary landscape for M^pro^ drug resistance.

## Introduction

The ability to predict evolutionary trajectories remains a central challenge in biology because the outcomes of adaptation reflect a complex interplay between selection, chance, and historical contingency (Blount et al., 2018; de Visser and Krug, 2014). This challenge is particularly important for antimicrobial and antiviral drug resistance, where evolutionary adaptation can rapidly undermine therapeutic effectiveness (Coffin, 1995; Irwin et al., 2016). Although advances in high-throughput mutational scanning now allow systematic measurement of the effects of individual mutations, resistance evolution typically involves the sequential accumulation of multiple substitutions (Maldarelli et al., 2013; Palmer and Kishony, 2013; Weinreich et al., 2006). As a result, the predictive value of single-mutant measurements depends on the extent to which mutational effects are preserved as genetic backgrounds change.

Epistasis, the dependence of mutational effects on genetic background, can strongly shape evolutionary outcomes (Starr and Thornton, 2016; Weinreich et al., 2006). In particular, sign epistasis, in which a mutation that is beneficial in one genetic background becomes deleterious in another, can constrain evolutionary pathways and limit the predictability of adaptation (Kvitek and Sherlock, 2011; Poelwijk et al., 2007). Conversely, positive interactions among individually modest mutations can create unexpected evolutionary routes to adaptation (Gong et al., 2013; Podgornaia and Laub, 2015). Understanding the prevalence of epistasis is therefore essential for determining whether future resistance trajectories can be anticipated from measurements of individual mutations.

The SARS-CoV-2 main protease (M^pro^) provides an important system for investigating these questions. M^pro^ is required for viral replication and is the target of nirmatrelvir, the antiviral component of Paxlovid (Hammond et al., 2022; Owen et al., 2021). Although nirmatrelvir has proven highly effective clinically, resistant variants can be generated experimentally and resistance-associated substitutions have been observed at multiple positions within M^pro^ (Iketani et al., 2023; Jochmans et al., 2023; Moghadasi et al., 2023). Several resistance mutations reduce protease function, suggesting that successful evolutionary trajectories may require compensatory changes that restore activity while maintaining drug tolerance. However, it remains unclear whether combinations of mutations produce largely predictable phenotypes or whether extensive epistasis substantially reshapes the resistance landscape.

Previous deep mutational scanning studies have generated comprehensive maps of the effects of individual M^pro^ substitutions on enzyme function and nirmatrelvir susceptibility (Flynn et al., 2024, 2023, 2022). Here, we extend these analyses to combinations of mutations. We measured the functional and drug-tolerance consequences of more than 4,000 pairwise combinations of M^pro^ substitutions previously identified as increasing enzyme activity and/or nirmatrelvir tolerance. This dataset allowed us to systematically evaluate how genetic background influences mutational effects and to identify mutational pathways with the greatest potential to generate highly resistant variants.

We find that sign epistasis is uncommon across the M^pro^ resistance landscape. Mutations that increase or decrease enzyme activity or drug tolerance generally retain those effects across diverse genetic backgrounds, making the phenotypes of most double mutants largely predictable from the properties of their constituent substitutions. Variants exhibiting both high function and high drug tolerance are dominated by trajectories involving the resistance mutation E166V, whereas highly resistant variants lacking E166V arise only through rare synergistic interactions among mutations with modest individual effects. Together, these results suggest that the earliest pathways to nirmatrelvir resistance are substantially more predictable than anticipated and are dominated by a limited set of accessible mutational trajectories.

## Results

To determine how combinations of mutations shape the evolution of M^pro^ drug resistance, we constructed a SARS-CoV-2 M^pro^ mutant library containing pairwise combinations of previously identified substitutions that increase tolerance to nirmatrelvir and/or enzyme activity. The library was designed based substitutions that conferred significantly increased tolerance to nirmatrelvir (Flynn et al., 2023) and/or substitutions that exhibited increased enzyme activity in both yeast-growth and FRET-based functional assays (Flynn et al., 2024, 2022). To focus our analyses on substitutions likely to occur in circulating viruses, we excluded amino acid changes requiring more than a single nucleotide change from wild-type M^pro^. In total there were 95 individual substitutions we chose to analyze (Table S1), resulting in 4,465 possible pairwise combinations.

The combinatorial mutant library was synthesized by Twist Bioscience containing the selected pairwise combinations as well as the corresponding single substitutions. Because library construction relied on primer-based mutagenesis, some mutation pairs located in close proximity within the coding sequence were not represented in the final library. WT M^pro^ and catalytically inactive C145A and C145* variants were included as internal positive and negative controls. The library was cloned into a yeast expression vector under an inducible promoter. As in our previous work (Flynn et al., 2022), we used a barcoding strategy to efficiently track the frequency of mutants across the 915 bp M^pro^ gene. After constructing the plasmid library, we inserted a N18 sequence into an inert region of the plasmid. We created a barcode-substitution lookup table by sequencing across the barcode and open reading frame using PacBio sequencing. We then used Illumina sequencing of barcodes and the lookup table to provide efficient and accurate tracking of the frequency of variants in samples from bulk functional experiments.

To assess the function of library variants, we used a CFP-YFP FRET reporter assay that we previously developed for bulk analysis of M^pro^ activity (Figure 2). In this assay, the Nsp4/5 cleavage site, which is located immediately upstream of M^pro^ in the viral polyprotein, is inserted between a CFP-YFP FRET pair. Cleavage of the Nsp4/5 sequence by M^pro^ separates the fluorophores, disrupting FRET and decreasing YFP fluorescence, thereby providing a direct readout of protease activity. M^pro^ expression was induced for 65 minutes, a time point at which the wild-type enzyme cleaved approximately 50% of the reporter substrate (Table S2). This intermediate level of reporter cleavage allowed us to detect both increases and decreases in protease activity relative to wild type.

**Figure 1.**
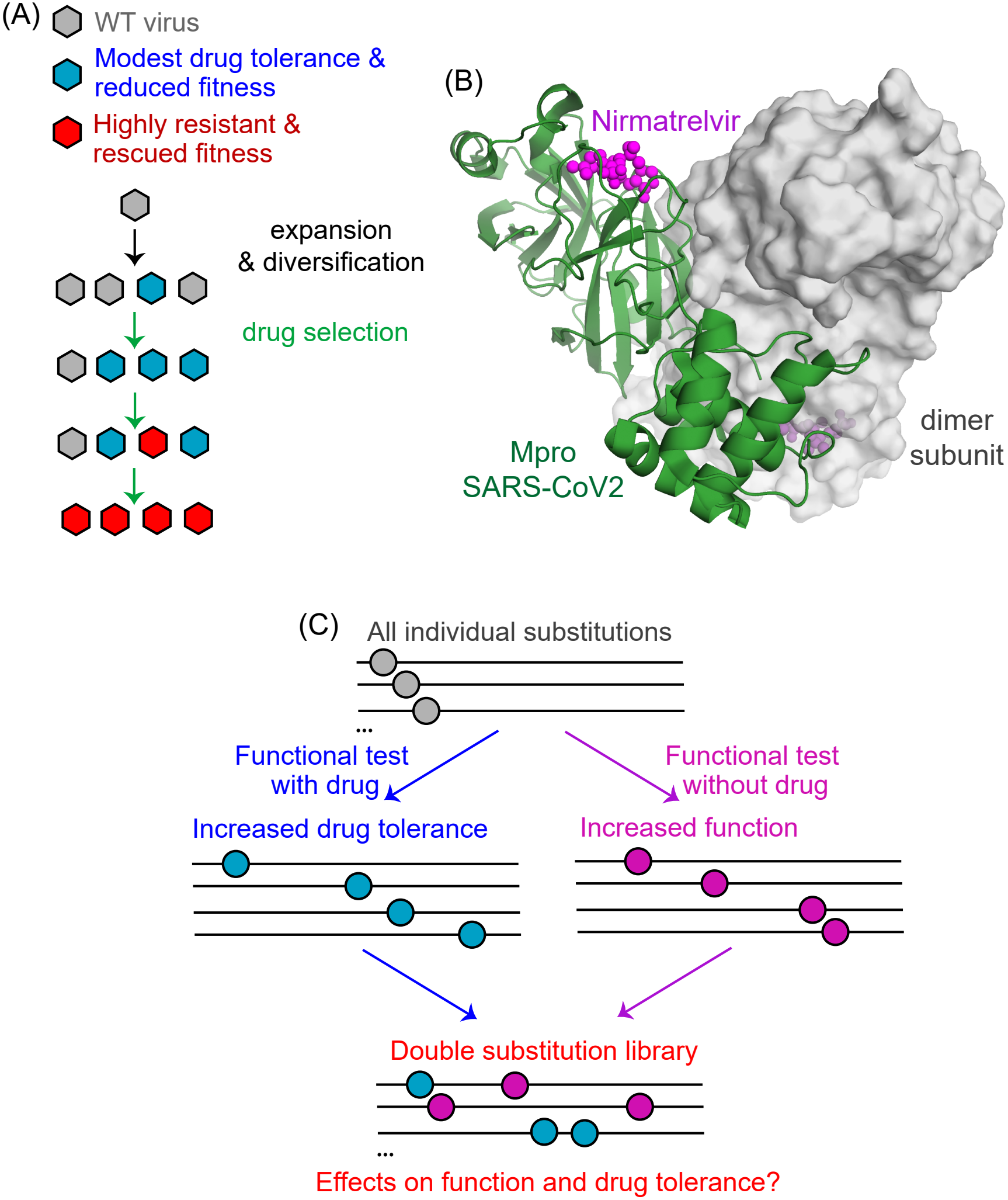
Evolution of drug resistance by multiple substitutions. (A) The presence of a drug selects for substitutions with increased tolerance that often come with a fitness tradeoff in drug-free conditions. Continued amplification in the presence of drug selects for secondary substitutions with strong drug tolerance and rescued fitness. (B) Molecular representation of the main protease (M^pro^) from SARS-CoV2 bound to nirmatrelvir (Owen et al., 2021), the anti-viral component of Paxlovid^TM^. (C) Systematic approach to analyze double substitutions likely to contribute to strong drug resistance. Previous mutational scanning of all single substitutions identified variants that either increased drug tolerance or enzyme function that were used here to systematically generate double substitution combinations and analyze their impacts on both function and drug tolerance.

**Figure 2.**
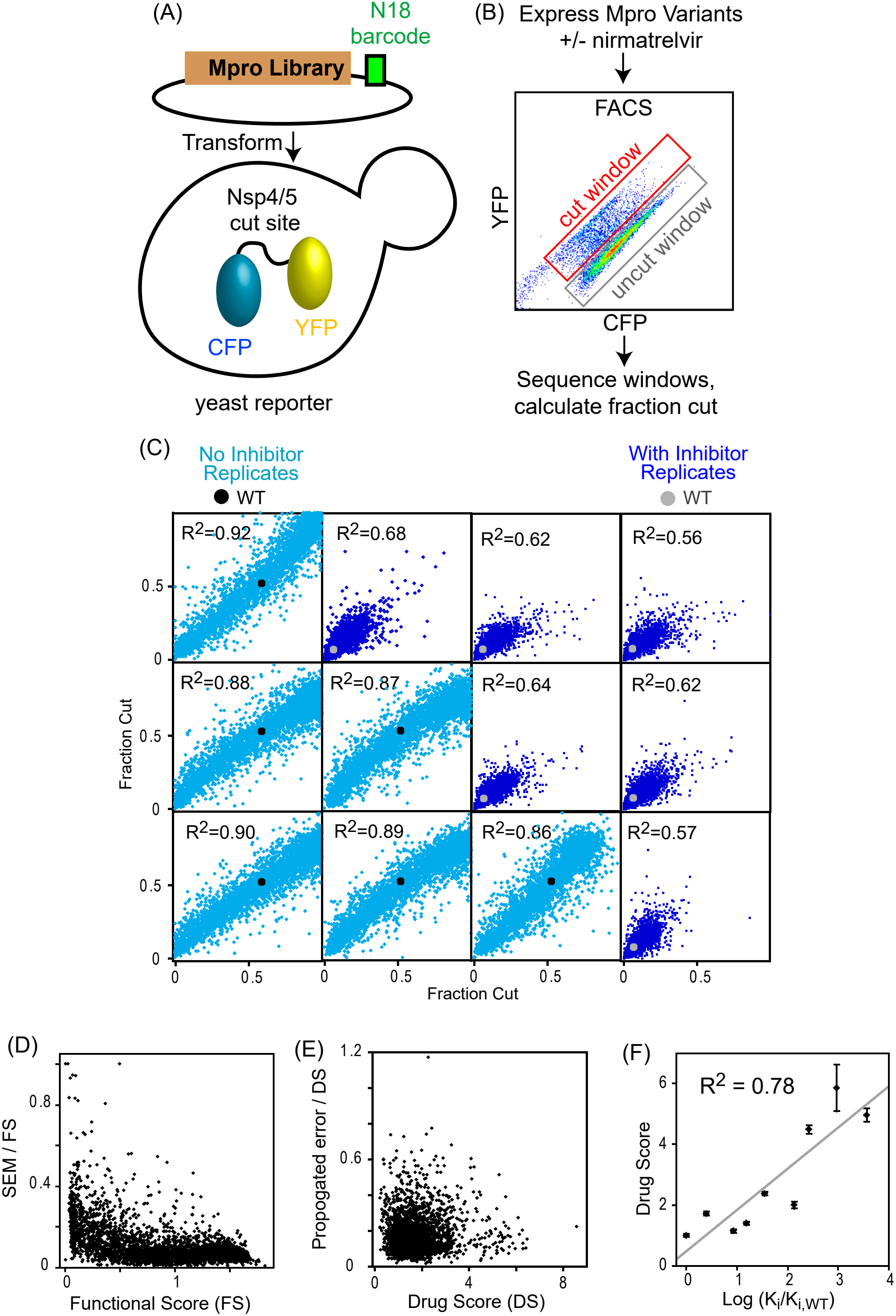
Experimental approach and reproducibility. (A) Setup of the M^pro^ library and yeast reporter. (B) Flow cytometry profile illustrating the separation of cut and uncut populations. (C) Comparison of cutting efficiency for variants from four experimental replicates with and without nirmatrelvir. (D) Analysis of measurement noise across the dataset of measurements of enzyme function without inhibitor. Functional scores of 1 correspond to the activity of WT in our assay. (E) Analysis of measurement noise across measurements of drug tolerance. Drug scores of 1 correspond to the drug tolerance of WT in our assay. (F) Correlation of drug scores with relative inhibition measurements previously reported for a small set of individual M^pro^ variants using purified proteins.

Following induction of M^pro^ expression, cells were sorted into populations exhibiting high or low FRET signals, corresponding to uncleaved and cleaved reporter substrate, respectively (Figure 2B). Barcode sequencing of the sorted populations was then used to calculate a functional score (FS) defined as the fraction of the mutant in the cut population and normalized such that a score of 1 represents wild-type activity (Table S2). Four independent biological replicates, each derived from a separate transformation of the library, were performed. After quality filtering, the final dataset contained functional measurements without inhibitor for all 95 single substitutions and 4178 (94%) of the intended double substitution variants (Table S2). Functional scores across all replicate experiments were strongly correlated, indicating that measurements were highly reproducible (R^2^ = 0.89-0.93) (Figure 2).

To systematically evaluate the effects of all mutations on nirmatrelvir susceptibility, we repeated the bulk M^pro^ activity experiments in the presence of inhibitor. Because yeast possess numerous drug efflux pumps, experiments were conducted in the Δ8 strain, which lacks eight major efflux pumps, and cultures were supplemented with a low concentration of SDS to enhance cell permeability. Variant activity was then measured in the presence or absence of 2 μM nirmatrelvir, a concentration that reduced wild-type M^pro^ function by approximately 90% in this strain (Figure 2C and Table S2).

For each variant, we calculated a drug score (DS) defined as the ratio of activity with inhibitor to without inhibitor normalized to the corresponding ratio observed for wild-type M^pro^ (Figure 2 and Table S2). We chose to focus our analyses of drug tolerance on variants with FS > 0.25 as variants with lower activity exhibited high levels of noise in drug score and should also be subject to negative selection due to their poor enzyme function. This approach enabled sensitive detection of mutations that alter inhibitor tolerance while distinguishing these effects from changes in enzyme activity.

Measurements of cutting efficiency with and without drug were largely reproducible across the four biological replicates (Figure 2C). Nirmatrelvir reduces the spread of the fraction cut measurements and results in R^2^ in the range of 0.56-0.68 that are lower compared to measurements without inhibitor (R^2^ of 0.86-0.92). Functional scores (FS) for each variant were calculated by normalizing the fraction cut so that WT has a FS of 1 (Figure 2D). In our previous work, we found that FS calculated in this way correlate well (R^2^=0.86) with measurements of k_cat_/K_M_ (Flynn et al., 2022). Drug scores (DS) for each variant were calculated based on the ratio of the fraction cut with and without inhibitor and normalized so that WT has a drug score of 1 (Figure 2E). Our measurements of drug score correlate (R^2^=0.78, Figure 2F) with K_i_ measurements made with purified proteins by other labs (Hu et al., 2023; Lo et al., 2024; Zvornicanin et al., 2025) when plotted on a log scale, consistent with the expected relationship between these measurements and indicating that drug scores are reasonable estimates of inhibitor affinity.

To visualize the effects of pairs of mutations on M^pro^ activity, we generated a heatmap of functional scores for measured variants sorted according to the functional scores of their constituent single mutations (Figure 3). A noticeable global pattern emerged: double mutants composed of two low function single mutations generally displayed reduced function, whereas combinations of two highly functional or hyperactive single mutations tended to retain high activity. This organization produced a smooth transition from low-functioning variants (red) to WT-like variants (white) and highly functional variants (blue) across the heatmap. Although isolated exceptions were observed, the overall pattern was remarkably regular, suggesting that the effects of most mutations combine in a largely predictable manner and that sign epistasis is relatively uncommon.

**Figure 3.**
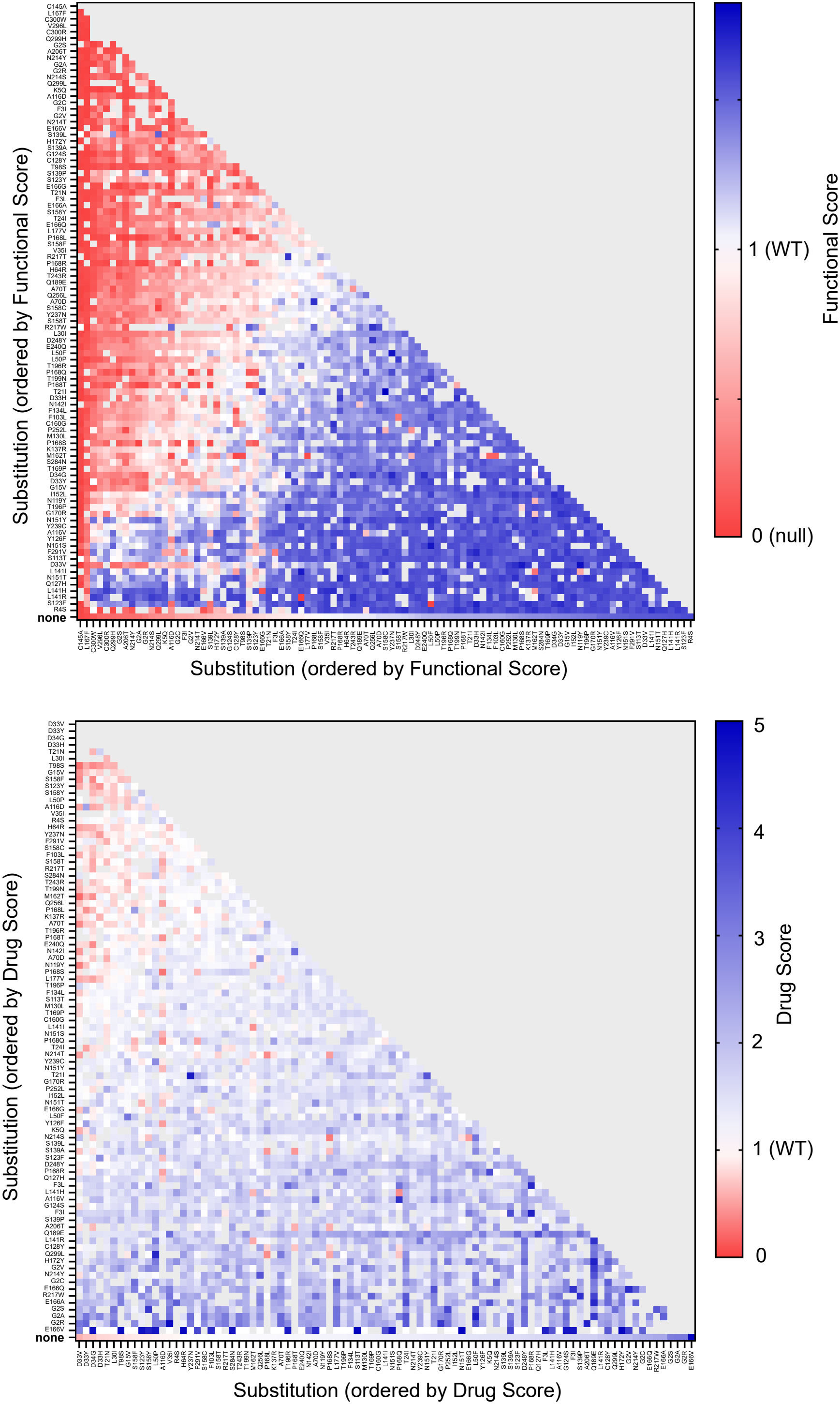
Heatmap representation of functional scores (A) and drug scores (B). Substitutions are organized by their individual effects and the impacts of single substitutions are shown in the bottom rows of each panel.

A similar pattern was observed for drug tolerance scores (Figure 3). Double mutants containing two drug-tolerant single mutations generally exhibited elevated drug tolerance, whereas combinations of drug-sensitive mutations tended to remain drug sensitive. Of note, the pattern is less consistent for drug scores compared to functional scores, consistent with both greater measurement noise for drug scores and a stronger likelihood of unpredictable effects from combined substitutions.

We sought to systematically quantify how each substitution influenced the effects of other substitutions. To do this, we compared the functional scores and drug scores of all variants in each mutant background to their corresponding scores measured in the wild-type background. Figure 4 illustrates the strategy we used for this analysis: substitutions that broadly increase the activity or drug tolerance of other variants shift scores above those observed in the wild-type background (green regions in Figure 4A&B), whereas mutations that decrease the activity or drug tolerance of other variants shift scores below wild-type values (red regions in Figure 4A&B).

**Figure 4.**
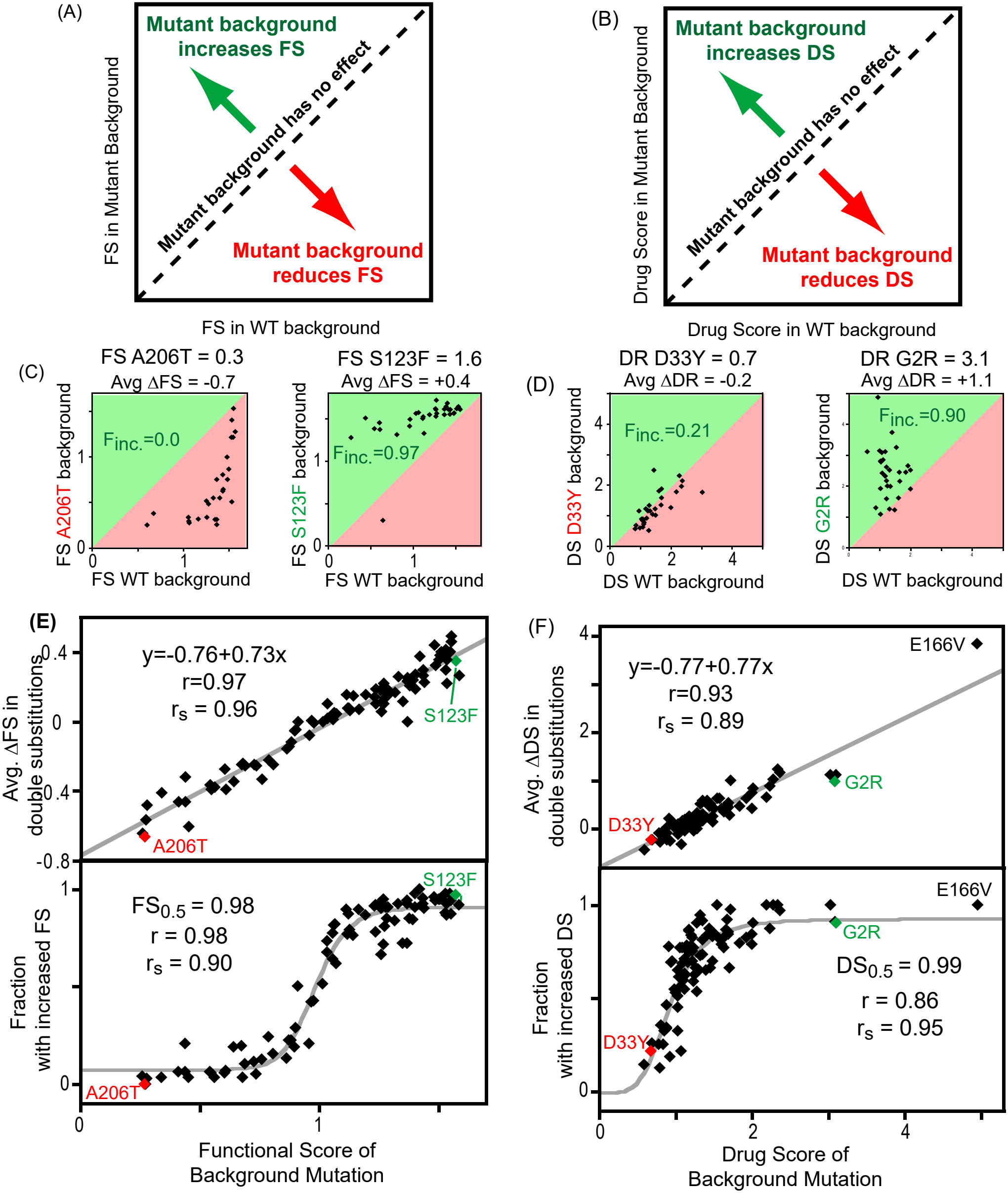
Sign epistasis is rare. Approach used to compare the interdependence of substitutions on functional score (A) or drug score (B). Plots illustrating the impact of a strong and weak substitution for functional score (C) and drug score (D). The functional score (E) or drug score (F) of a substitution on its own strongly correlates with its impact when combined with a second substitution.

For example, the high-functioning mutant S123F (FS = 1.6) generally increased the functional scores of other variants when present as a background mutation, while the low-functioning mutant A206T (FS=0.3) broadly reduced functional scores of other variants (Figure 4C). A similar overall trend was observed for drug tolerance, where the highly drug-tolerant mutation G2R (DS=3.1) tended to increase the drug tolerance scores of other variants, whereas the drug-susceptible mutation D33Y (DS=0.7) generally reduced them (Figure 4D). Of note, the distributions for drug scores (Figure 4D) are more scattered than the distribution for functional scores (Figure 4C), suggesting a higher level of mutational interdependencies for drug scores than functional scores. Our data are not well suited for analyses of epistasis on the magnitude of effects on functional or drug scores because of non-linearity in our scoring metrics (e.g. there is a ceiling on functional scores of about 1.7).

We applied the analysis in Figures 4C&D to all variants with both FS and DS in the dataset (Figure S1,S2) and found that the direction of effects of mutations on M^pro^ function and drug tolerance were highly conserved across genetic backgrounds (sign epistasis was rare). The functional effect of a mutation in the wild-type background was strongly predictive of the direction of its effect when combined with a second mutation. Mutations that increased function or drug tolerance in the wild-type background generally enhanced function or drug tolerance across many secondary mutant backgrounds.

To investigate trends across the dataset, we quantified the effects of each substitution in multiple genetic backgrounds based on the average change in FS or DS as well as the fraction of combinations that increased FS or DS (Figure 4E&F). The average change in FS shows a strong linear correlation (R^2^=0.94) with the FS of a substitution on its own (Figure 4E), indicating that mutational interdependencies were modest relative to noise and/or homogeneously distributed across the dataset. The fraction of double substitutions with increased FS exhibited a sigmoidal relationship with activity measured for the substitution alone (Figure 4E, bottom panel). The inflection point of the fit was close to the WT functional score (FS_0.5_=0.98), indicating that whether a substitution improves or impairs function on its own largely determines its tendency to increase or decrease the functional score in double substitutions. The lack of obvious outliers in this analysis further indicates that sign epistasis was rare for functional scores. We observe similar trends across the drug score dataset (Figure 4F), indicating that sign epistasis is also rare for this property. Of note, the substitution with the highest drug score (E166V) has an average change in drug score with other substitutions that is above the fit line, indicating that E166V has a strong tendency to increase the drug score of other substitutions.

We next focused on mutations with the largest effects on enzyme activity and drug tolerance (Figure 5). Because highly drug-tolerant mutations often exhibit reduced enzymatic activity, creating a tradeoff between resistance and fitness (de Visser and Krug, 2014; Nijhuis et al., 1999; Pfeiffer and Kirkegaard, 2003), we sought to determine whether activity-enhancing mutations could compensate for these functional defects. To address this question, we first examined the effects of activity-enhancing substitutions in the background of E166V, the mutation with the highest drug tolerance score in our dataset and a well-established nirmatrelvir resistance mutation. Mutations that significantly increased functional score in the wild-type background almost universally increased activity in the E166V background as well (Figures 5C, S1). Similarly, E166V increased the drug score of all measured double substitutions (Figures 5D and S2). Extending these analyses across all highly functional or highly drug-tolerant individual variants highlighted in the yellow and blue boxes in Figure 5A revealed a similar trend, with activity-enhancing mutations generally increasing the function of resistant variants (Figure 5E), consistent with the rare observation of sign epistasis across the dataset. For drug tolerance, we also observed that single substitutions with strong DS were more likely to cause significant increases in the drug score of double mutations (p<0.05, T-test) than significant decreases.

**Figure 5.**
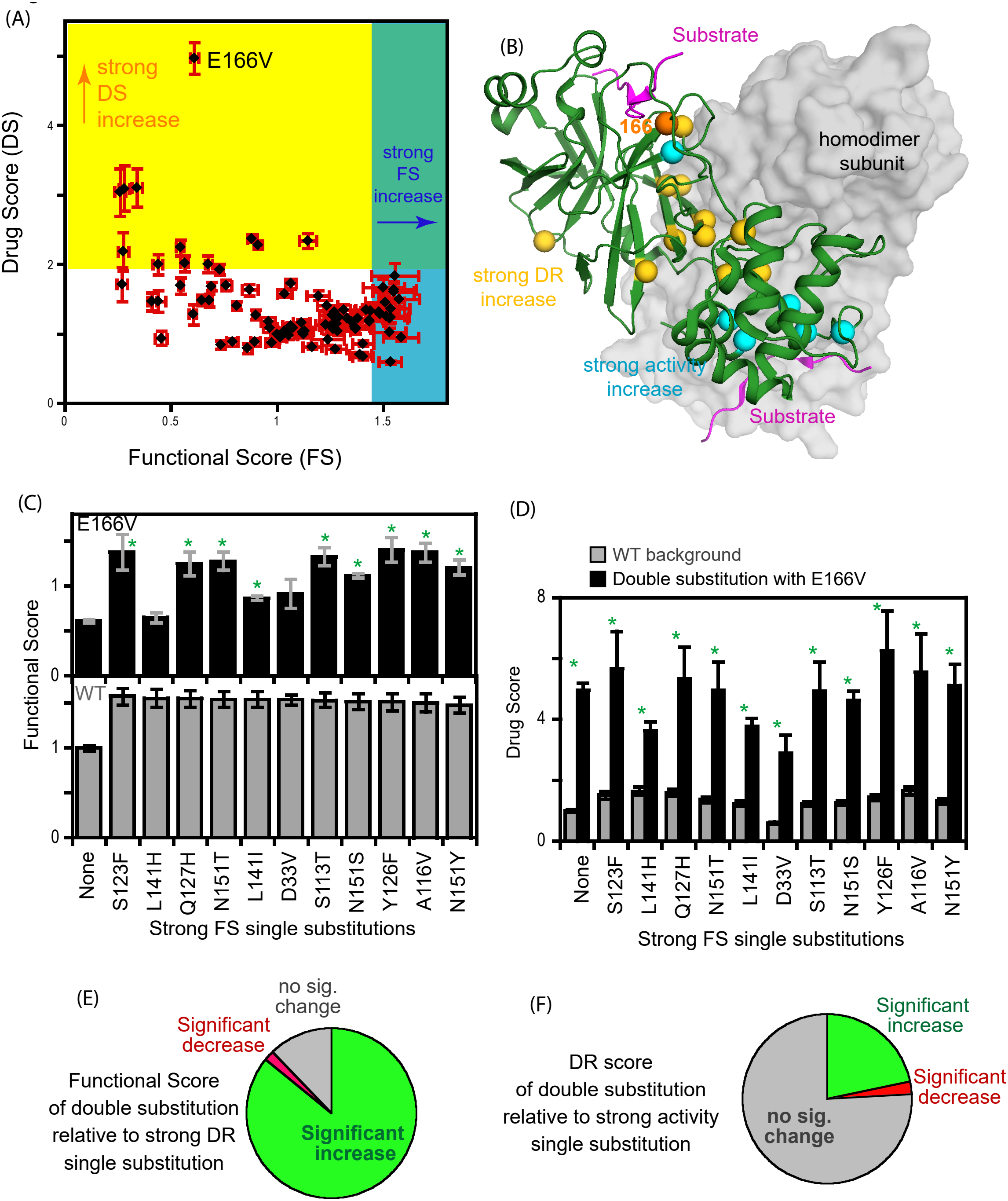
Analysis of substitutions with the largest functional or drug scores. (A) Distribution of drug scores and functional scores of individual substitutions. Error bars represent SEM. Cutoffs were chosen for functional score (1.45) and drug score (2.0) to focus on the strongest variants for each category without any substitutions falling in both categories. (B) Molecular representation of M^pro^ bound to peptide substrate (Shaqra et al., 2022) illustrating the location of single substitutions that were categorized as strongly increasing functional score (blue spheres) or drug score (yellow spheres). The E166V substitution that had the highest individual drug score is shown as an orange sphere. Substitutions with high functional scores increased the functional score of E166V (C), and E166V increased the corresponding drug score (D). (E) Most mutations with high functional scores (yellow region of panel A) led to significant increases in functional scores when combined with substitutions with high drug scores based on T-tests. (F) T-test analyses for drug score among combinations of substitutions with high drug score or high functional score were most commonly unable to determine significance based on T-tests, but when they were significant they were mostly increased.

To identify the combinations of mutations with the greatest potential to contribute to viral expansion under strong inhibitor selection, we examined the distribution of functional and drug scores for all measured variants (Figure 6). Variants exhibiting both high function and high drug tolerance are expected to represent the greatest resistance risk, as they combine maintenance of enzymatic activity with reduced susceptibility to nirmatrelvir. A strikingly significant (bootstrap) majority of double mutants within this high-function, high-drug-tolerance region (see green region in Figure 5A) contain E166V (Figure 6B).

**Figure 6.**
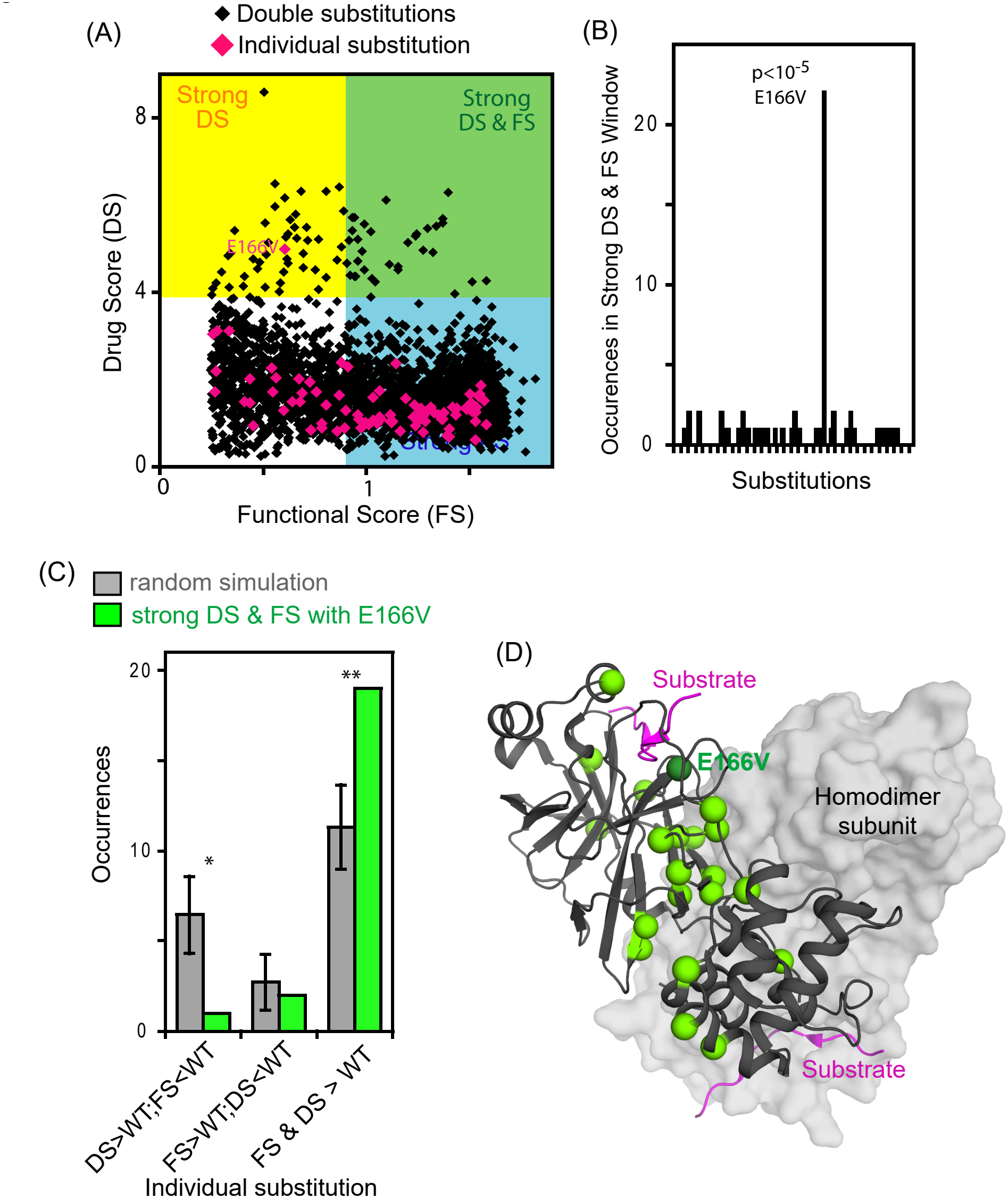
Analysis of double substitutions with strong drug tolerance and function. (A) Distribution of functional score and drug score for all measured variants. (B) Most individual substitutions in our libraries were observed in 0, 1, or 2 of the double substitution variants with strong drug tolerance and function (green window in panel A), while E166V was observed in 22 of these variants. Significance of the high occurrence of E166V was analyzed using a bootstrap approach with random sampling. (C) Variants with strong drug score and functional score (green region of panel A) that contained E166V disproportionately also included a second substitution with increased FS and DS relative to WT. Statistical significance was determined by bootstrap using random sampling of individual substitutions. Error bars for the random sampling indicate standard deviations. (D) Molecular representation of M^pro^ indicating the location of E166V (dark green sphere) and secondary substitutions with E166V that led to strong drug and functional scores.

We examined the mutations that accompanied E166V within the high-function, high-drug-tolerance region (Figure 6C). These substitutions were significantly enriched for mutations that increased both functional score and drug tolerance on their own compared to random sampling. In contrast, mutations that enhanced only one of these properties combined with E166V less than in random simulations. Thus, the most concerning variants for drug resistance arise primarily through the combination of E166V with mutations that simultaneously improve enzyme function and drug tolerance. Structural mapping of these secondary substitutions showed that they were distributed across the M^pro^ structure (Figure 6D). These findings are consistent with the broader trends observed throughout the dataset, in which the direction of effects of individual mutations are generally preserved when combined.

Although E166V was present in the vast majority of double mutants exhibiting both high function and high drug tolerance, ten double substitution variants fell within this high-risk category without containing E166V (Fig. 7A). To understand the basis of these variants, we examined the functional and drug tolerance scores of their constituent single mutations. Individually, the mutations comprising these double mutants occupied a substantially broader and more moderate region of functional score-drug score space. Many other combinations of mutations that fall within this region failed to generate variants with both high function and high drug tolerance. While roughly one third of measured double substitutions with E166V exhibited high functional and drug scores, combinations of other substitutions rarely did (Figure 7B). Structural mapping of the substitutions contributing to these E166V-independent variants showed that they were broadly distributed (Figure 7C).

**Figure 7.**
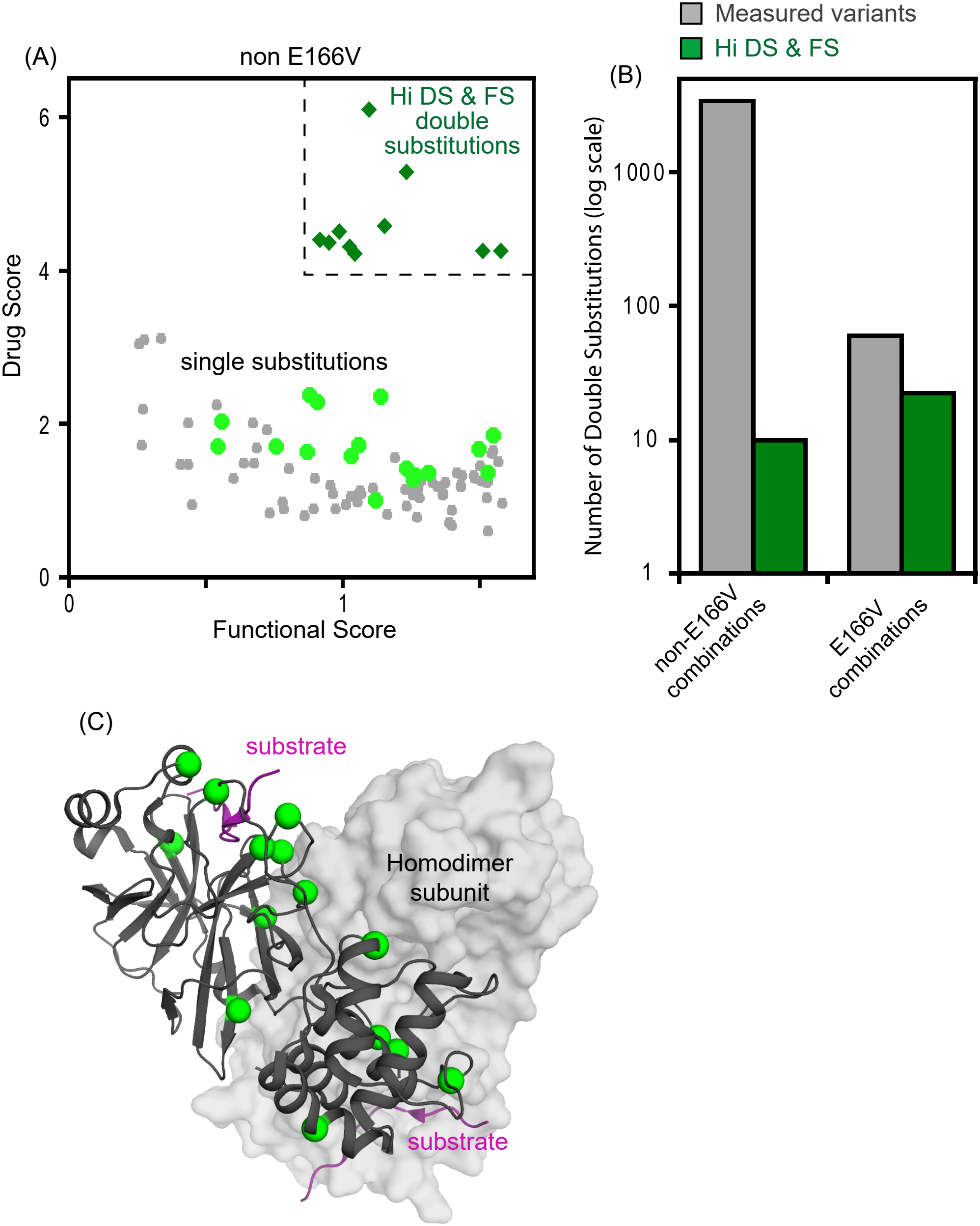
Analysis of variants with strong drug tolerance and function that do not include E166V. (A) Distribution of functional and drug scores. (B) Prevalence of variants with high drug and functional scores relative to total double substitution variants analyzed. (C) Location of substitutions on the M^pro^ structure that led to strong functional and drug scores without E166V.

**Figure 8.**
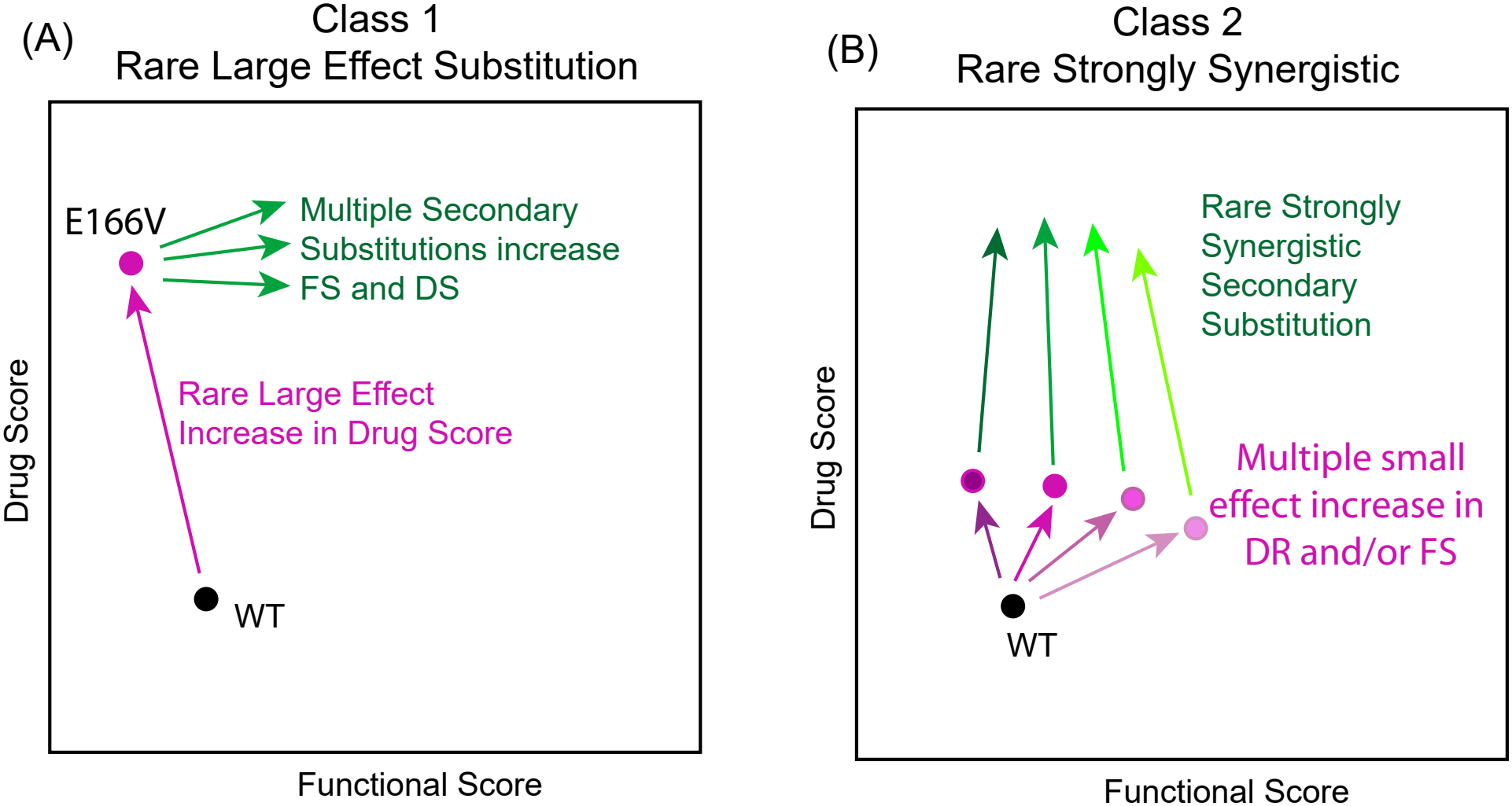
Classes of mutational pathways observed to lead to strong drug tolerance and function. (A) A rare mutation (E166V) with strong drug tolerance and reduced function could combine with many secondary mutations. (B) A large number of smaller effect mutations could on rare occasions form combinations with strong drug tolerance and function.

Thus, the exceptional properties of these ten double substitution variants cannot be explained solely by the effects of their individual component mutations. Instead, these combinations appear to interact in a manner that produces unusually high levels of both function and drug tolerance relative to other double mutants assembled from mutations with comparable individual effects, suggesting a synergistic interaction between the component substitutions.

## Discussion

Understanding how resistance evolves requires determining not only the effects of individual mutations but also how those effects change when mutations are combined. Here, we systematically measured the functional and drug-tolerance consequences of more than 4,000 pairwise combinations of SARS-CoV-2 M^pro^ substitutions previously shown to influence enzymatic activity and/or susceptibility to nirmatrelvir. Several clear conclusions emerge from these data. First, the effects of individual mutations on both enzyme function and drug tolerance were remarkably consistent across genetic backgrounds, indicating that sign epistasis is uncommon within this region of M^pro^ sequence space. Second, mutations that enhanced activity or drug tolerance generally retained those effects when combined with other substitutions, making the consequences of most mutational combinations broadly predictable from the properties of their component mutations. Third, although most high-function and highly drug-tolerant variants arose through largely additive combinations of favorable substitutions, we identified a small number of double mutants whose phenotypes exceeded expectations based on the effects of their constituent mutations, suggesting that rare synergistic interactions may provide alternative evolutionary routes to resistance.

A striking feature of the dataset was the strong relationship between the effects of mutations measured in the wild-type background and their average effects across hundreds of secondary mutant backgrounds. Mutations that increased activity on their own almost invariably increased activity when introduced into other variants, while mutations that reduced activity generally remained deleterious. Similar trends were observed for drug tolerance. These findings indicate that the local fitness landscape surrounding contemporary SARS-CoV-2 M^pro^ is substantially smoother than might be expected for a protein evolving under conflicting constraints of catalytic function and drug susceptibility. Although epistasis clearly exists, particularly for drug tolerance, the direction of mutational effects was generally preserved. Such behavior is consistent with theoretical and experimental studies suggesting that sign epistasis is often relatively uncommon among functional protein variants, despite widespread variation in the magnitude of mutational effects (Araya et al., 2012; Starr and Thornton, 2016).

The rarity of sign epistasis has important implications for predicting antiviral resistance evolution. Evolutionary forecasting becomes substantially more tractable when mutations have consistent directional effects across genetic backgrounds because measurements obtained from individual substitutions remain informative as additional mutations accumulate. Deep mutational scanning studies have successfully identified resistance mutations in several viral proteins, but the predictive value of these approaches depends on the extent to which single-mutant effects generalize to more complex genotypes. Our results suggest that, for SARS-CoV-2 M^pro^, the functional and resistance properties of many double mutants can be anticipated from measurements of their constituent substitutions. This observation provides experimental support for the use of single-mutant datasets as a foundation for forecasting future resistance trajectories and prioritizing variants for surveillance.

Another notable result was the apparent independence of activity-enhancing and resistance-enhancing mutations. Previous studies of both viral and cellular proteins have demonstrated that resistance mutations frequently impose fitness costs that must subsequently be compensated through secondary substitutions. For M^pro^, several resistance-associated substitutions, including E166V, substantially reduce enzymatic activity despite conferring strong reductions in inhibitor susceptibility. Our data indicate that mutations that increase protease activity generally retain that beneficial effect when introduced into resistance backgrounds. Thus, activity-enhancing substitutions may provide a readily accessible mechanism for compensating the fitness costs imposed by resistance mutations. Because these compensatory effects appear largely predictable and suffer little disruption from sign epistasis, resistance evolution may proceed through stepwise accumulation of mutations that independently improve drug tolerance and restore catalytic function.

Among all mutations examined, E166V emerged as the dominant determinant of high-level nirmatrelvir tolerance. E166V not only exhibited the strongest drug-tolerance phenotype among single substitutions but also increased drug tolerance in nearly every genetic background examined. Consequently, the overwhelming majority of double mutants occupying the high-function, high-drug-tolerance region of phenotype space contained E166V. This finding is consistent with extensive biochemical, structural, and clinical evidence identifying E166 as a critical determinant of nirmatrelvir binding (Hu et al., 2023; Iketani et al., 2023; Jochmans et al., 2023; Moghadasi et al., 2023; Owen et al., 2021). Structural studies have shown that E166 participates in key interactions that help organize the inhibitor-binding site, and disruption of these interactions substantially reduces inhibitor affinity while preserving sufficient catalytic activity to support viral replication. Our results suggest that once E166V arises, subsequent acquisition of activity-enhancing or modestly resistance-enhancing mutations can readily generate genotypes with both strong resistance and near-wild-type function.

The enrichment of mutations that independently improve both activity and drug tolerance among high-risk E166V-containing double mutants provides additional insight into likely evolutionary trajectories. Rather than requiring highly specific compensatory interactions, the most concerning variants can largely be explained by combinations of mutations whose individual effects already move the phenotype in favorable directions. This result reinforces the view that resistance evolution in M^pro^ may often proceed through relatively accessible mutational pathways. Mutations that simultaneously enhance catalytic performance and reduce inhibitor susceptibility are expected to experience particularly strong positive selection in treated individuals because they alleviate the fitness-resistance tradeoff that otherwise constrains resistance evolution.

Despite these largely additive trends, our analysis also identified a small set of double mutants that achieved both high function and high drug tolerance without containing E166V. These variants were uncommon and could not be readily explained by the individual properties of their constituent substitutions. Instead, they appeared to possess levels of function and drug tolerance that were disproportionately high relative to other variants assembled from mutations with similar single-mutant effects. Such variants represent examples of positive epistasis in which specific combinations of substitutions generate phenotypes that exceed expectations based on their individual contributions. Although rare, these interactions may be particularly important because they reveal alternative routes to substantial resistance that would not be predicted solely from analyses of single mutations. Continued surveillance should therefore not focus exclusively on known major resistance substitutions but should also consider combinations of individually modest mutations that have the potential to interact synergistically.

Several limitations should be considered when interpreting these findings. First, our measurements were obtained using a yeast-based reporter system rather than viral replication assays. While functional scores correlate strongly with biochemical measurements of catalytic efficiency and drug scores correlate with independently measured inhibitor affinities, enzymatic activity does not fully capture all determinants of viral fitness. Second, our library was restricted to pairwise combinations of substitutions and therefore does not address higher-order epistatic interactions that may emerge as additional mutations accumulate. Third, our analysis focused on substitutions accessible through single nucleotide changes, which are most relevant to short-term viral evolution but do not encompass the full range of possible resistance mutations. Finally, non-linearities in our scoring metrics limit our ability to quantitatively dissect epistatic effects on phenotype magnitude, although they do not affect conclusions regarding the directionality of mutational effects.

In summary, this study provides a systematic view of how pairwise combinations of M^pro^ mutations influence enzymatic activity and nirmatrelvir tolerance. The resistance landscape is characterized by a high degree of predictability, with sign epistasis being rare and mutational effects generally retaining their direction across diverse genetic backgrounds. These properties favor evolutionary trajectories in which resistance and compensatory mutations accumulate in a largely stepwise fashion. At the same time, the identification of rare synergistic mutant combinations demonstrates that unexpected resistance pathways remain possible. Together, these findings suggest that while single-mutant measurements provide a powerful framework for forecasting M^pro^ evolution, continued monitoring of combinatorial variants will be important for anticipating future threats to the long-term durability of nirmatrelvir and related protease inhibitors.

## Methods

### Generation of Mutant Libraries

The 95 substitutions identified as increasing enzyme activity and/or tolerance to nirmatrelvir (Table S1) were synthesized into a double substitutions combinatorial library. The library was synthesized by Twist Bioscience in two steps. First, a pool containing each selected single mutant was generated. A second round of mutagenesis was then used to introduce mutations at the additional positions, generating pairwise combinations of the selected variants. All single mutants were also included in the final library. Because library construction relied on primer-based synthesis, some mutation pairs located in close proximity within the coding sequence were missing in the final library. The library also included the catalytically inactive M^pro^ variants, C145A and C145* which served as negative controls. The library was cloned and barcoded as described previously (Flynn et al., 2022). Briefly, the M^pro^ library was fused to an N-terminal Ubiquitin sequence and assembled into a yeast expression vector. The Ubiquitin-M^pro^ fusion protein is cleaved *in vivo* by endogenous Ub-specific proteases directly C-terminal to Ub, allowing expression of M^pro^ with its authentic N-terminal serine residue (Bachmair et al., 1986).

To enable precise control of the expression level of M^pro^ while minimizing toxicity associated with M^pro^ activity, expression of the Ub-M^pro^ library was placed under control of the β-estradiol-activated LexA-ER-AD transcription factor (Ottoz et al., 2014). The cloned library was barcoded with a randomized 18 bp nucleotide sequence and the barcodes were associated with the M^pro^ variants using PacBio sequencing as previously described (Flynn et al., 2022). The barcoded plasmid mutant library was combined with a plasmid containing wild-type M^pro^ associated with approximately 150 unique barcodes (Flynn et al 2022).

### Bulk FRET competition experiment

The FRET reporter strain was constructed as previously described by fusing a yellow fluorescent protein (YPet) and a cyan fluorescent protein (CyPet), with the SARS-CoV-2 M^pro^ Nsp4/5 M^pro^ cleavage site (TSAVLQ/SGFRKM) positioned between them. This CFP-YFP fluorescent pair has been optimized by directed evolution for intracellular FRET (Nguyen and Daugherty, 2005). Cleavage of the Nsp4/5 substrate sequence by active M^pro^ disrupts the FRET pair, reducing energy transfer between the fluorophores.

The CFP-YFP reporter construct was integrated at the HO locus of strain CMB970 (*Mat a ura3 leu2 his3 lys2 snq2::kanMX pdr3::kanMX pdr5::kanMX pdr1::nat1 yap1::nat1 Δpdr2 Δyrm1 Δyor1)*. This strain is derived from BY4741 and contains deletions of eight drug-efflux transporters to enhance intracellular accumulation of small molecules and improve sensitivity to inhibitors. The M^pro^ plasmid library was transformed into the reporter strain using a large scale lithium acetate/polyethylene glycol protocol (Gietz and Schiestl, 2007). Sufficient transformation reactions were performed to obtain approximately 5 million independent yeast transformations representing a 1000-fold average sampling of each intended protein variant. Following transformation, cells were recovered for 6 hours in synthetic dextrose media lacking histidine (SD-H). Cells were then washed three times in SD lacking histidine and uracil (SD-H-U) to remove extracellular DNA and select for maintenance of the M^pro^ expression plasmid.

The transformed library was expanded in SD-H-U media at 30°C for 48 hr to expand the library. To preserve the library, glycerol was added to 20% and aliquots were frozen at - 80 °C. Frozen aliquots were recovered by growth in SD -H-U at 30°C for 16 hours. Cultures were diluted into fresh SD-H-U media and grown for 3 hours before being divided into 40-ml cultures. Cultures received 2 uM nirmatrelvir from a 50 mM stock prepared in 100% DMSO or an equivalent volume of just DMSO (1.6 ul per 40 ml culture), and SDS was added to a final concentration of 0.005% to facilitate the uptake of nirmatrelvir. Ten minutes after addition of nirmatrelvir and SDS, M^pro^ expression was induced by addition of β -estradiol to a final concentration of 200 nM from a 10 mM stock prepared in 95% ethanol. Cultures were maintained at 30°C with shaking for 65 min. Approximately 10^7^ cells were collected from each culture and washed three times with ice cold tris-buffered saline containing 0.1% Tween and 0.1% bovine serum albumin (TBST-BSA). Cells were diluted to 10^6^ cells/mL and sorted for YFP and CFP expression on a FACS Aria II cell sorter. Cells exhibiting low FRET, indicative of efficient reporter cleavage and high M^pro^ activity, were collected into one population, whereas cells exhibiting high FRET, indicative of reduced reporter cleavage, were collected into a second population. Approximately 5 million cells were collected for each sorted population to ensure adequate library coverage. Sorted yeast cells were pelleted by centrifugation and stored at -80°C.

Four replicate competition experiments were performed. For each replicate, transformed library cultures were grown independently through inhibitor treatment, induction, fluorescence-activated cell sorting, DNA preparation, and sequencing.

### DNA preparation and sequencing

We isolated plasmid DNA from each FACS cell population for each replicate as described (Flynn et al., 2022). Purified plasmid DNA was linearized with restriction enzyme AscI (NEB). Barcodes were amplified with 25 cycles of PCR using the entire sample of extracted DNA from each cell population. PCR was performed using Phusion polymerase (NEB) and primers that add Illumina adapter sequences and a 6 bp identifier sequence used to distinguish cell populations and/or experimental replicates. PCR products were purified two times over silica columns (Zymo Research) and the DNA concentration was measured by qPCR using the KAPA SYBR FAST qPCR Master Mix (Kapa Biosystems) on a Bio-Rad CFX machine. PCR samples were combined and sequenced on an Illumina NextSeq instrument using a NextSeq 1000/2000 P2 100 cycle XLEAP SBS kit. The Illumina barcode reads were tabulated using custom scripts that have been deposited on GitHub (https://github.com/JuliaFlynn/BolonLab). Reads were filtered for Phred scores > 10 and strict matching to the expected template and identifier sequences. Filtered reads were parsed based on their identifier sequences. For each identifier sequence, the unique N18 barcode read was counted. Using the variant-barcode association table that was generated by PacBio sequencing as previously described (Flynn et al., 2022), the frequency of each mutant in each population was tabulated.

### Calculation of functional score and drug score

For each experimental repeat with and without inhibitor, the fraction of each variant that was in the cut window (FC) was determined using the equation below:

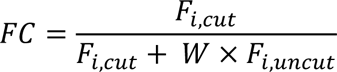

Where *F_i,cut_* is the fraction of sequence reads of variant i compared to total reads in the cut window. Similarly, *F_i,uncut_* is the fraction of sequence reads of variant *i* compared to total reads in the uncut window. The fraction uncut reads are weighted to account for differences in the number of cells in the cut and uncut flow cytometry windows (*W* is the ratio of the number of cells in the uncut window relative to the cut window). To reduce noise from variants with low read counts, FC was only calculated for variants with a read depth of 150 or greater in a replicate (from the sum of the cut and cut windows).

For variants with 2 or more FC measurements in a condition (with or without inhibitor) we used the mean to estimate the FC for the variant and the standard error of the mean as a measure of variation.

The functional score (FS) was calculated by normalizing the fraction cut without inhibitor of each variant to wild-type, and errors for the FS of each variant were estimated by propagation.

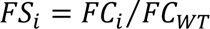

The drug score (DS) was calculated based on the following equation:

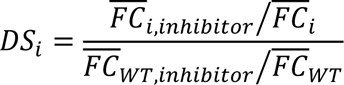

We estimated errors for the drug score by propagation. To limit noise in drug score measurements, they were only calculated for variants with functional scores without inhibitor of 0.25 or greater.

## Acknowledgements

This work was supported by a grant R21AI191052 from the National Institutes of Health to D.N.A.B. We thank the UMass Chan Flow Cytometry Core for their expertise and assistance with cell sorting experiments.

