## Supplementary figures and images for "A largely predictable resistance landscape for SARS-CoV-2 main protease"

### Supplemental Figure 1

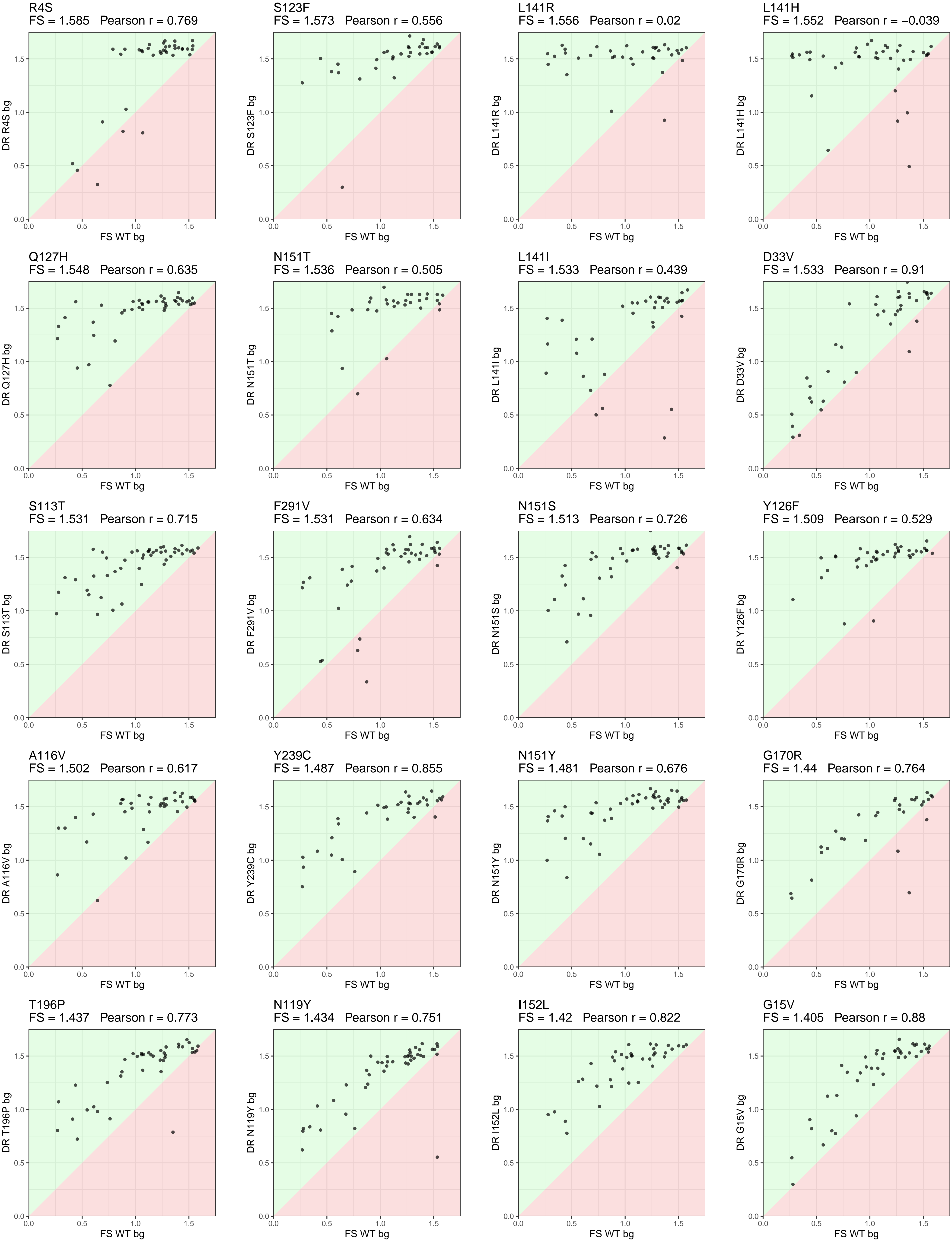

R4S
FS = 1.585 Pearson r = 0.769
DR R4S bg
FS WT bg
S123F
FS = 1.573 Pearson r = 0.556
DR S123F bg
FS WT bg
L141R
FS = 1.556 Pearson r = 0.02
DR L141R bg
FS WT bg
L141H
FS = 1.552 Pearson r = −0.039
DR L141H bg
FS WT bg
Q127H
FS = 1.548 Pearson r = 0.635
DR Q127H bg
FS WT bg
N151T
FS = 1.536 Pearson r = 0.505
DR N151T bg
FS WT bg
L141I
FS = 1.533 Pearson r = 0.439
DR L141I bg
FS WT bg
D33V
FS = 1.533 Pearson r = 0.91
DR D33V bg
FS WT bg
S113T
FS = 1.531 Pearson r = 0.715
DR S113T bg
FS WT bg
F291V
FS = 1.531 Pearson r = 0.634
DR F291V bg
FS WT bg
N151S
FS = 1.513 Pearson r = 0.726
DR N151S bg
FS WT bg
Y126F
FS = 1.509 Pearson r = 0.529
DR Y126F bg
FS WT bg
A116V
FS = 1.502 Pearson r = 0.617
DR A116V bg
FS WT bg
Y239C
FS = 1.487 Pearson r = 0.855
DR Y239C bg
FS WT bg
N151Y
FS = 1.481 Pearson r = 0.676
DR N151Y bg
FS WT bg
G170R
FS = 1.44 Pearson r = 0.764
DR G170R bg
FS WT bg
T196P
FS = 1.437 Pearson r = 0.773
DR T196P bg
FS WT bg
N119Y
FS = 1.434 Pearson r = 0.751
DR N119Y bg
FS WT bg
I152L
FS = 1.42 Pearson r = 0.822
DR I152L bg
FS WT bg
G15V
FS = 1.405 Pearson r = 0.88
DR G15V bg
FS WT bg
0.0
0.5
1.0
1.5

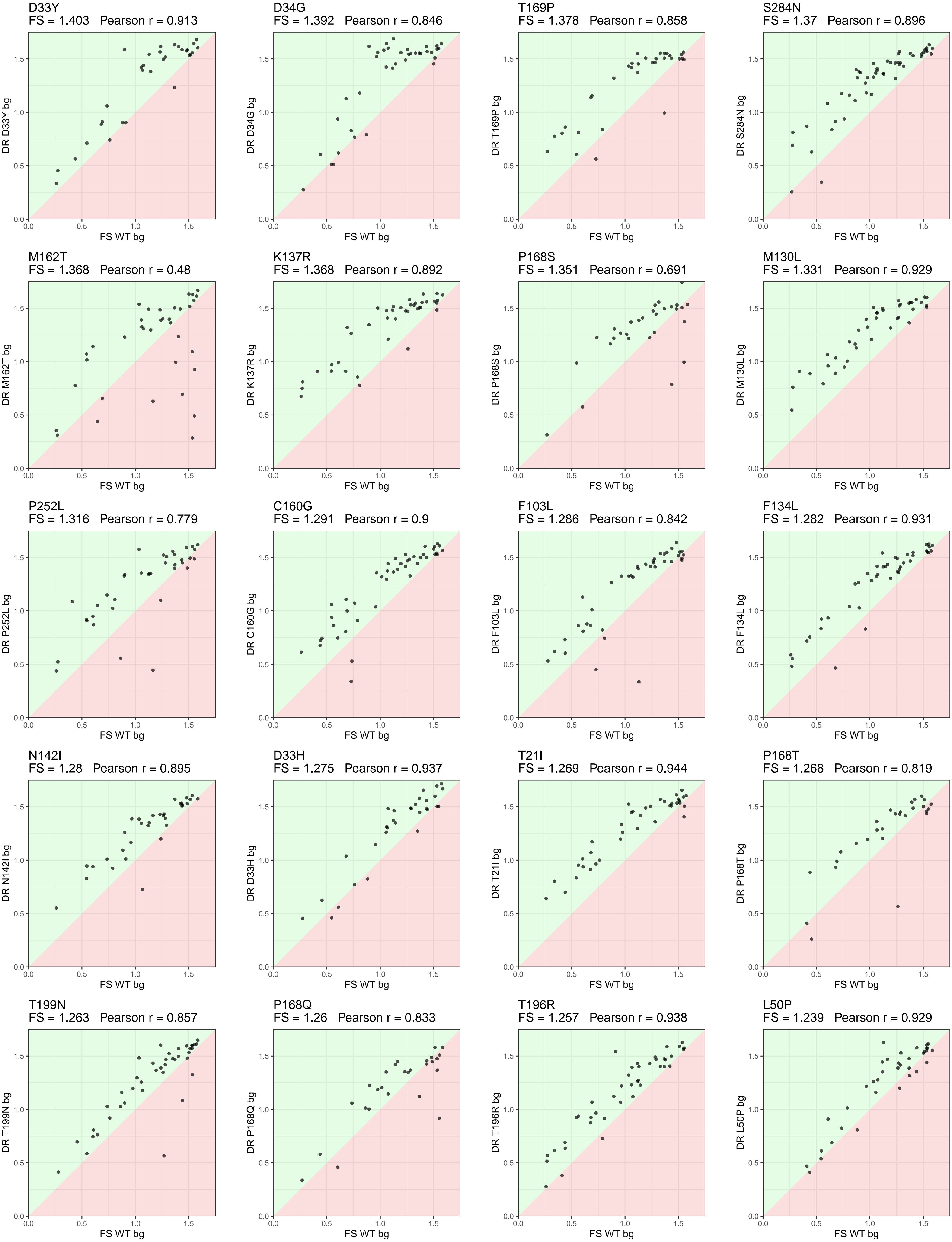

D33Y
FS = 1.403 Pearson r = 0.913
DR D33Y bg
FS WT bg
D34G
FS = 1.392 Pearson r = 0.846
DR D34G bg
FS WT bg
T169P
FS = 1.378 Pearson r = 0.858
DR T169P bg
FS WT bg
S284N
FS = 1.37 Pearson r = 0.896
DR S284N bg
FS WT bg
M162T
FS = 1.368 Pearson r = 0.48
DR M162T bg
FS WT bg
K137R
FS = 1.368 Pearson r = 0.892
DR K137R bg
FS WT bg
P168S
FS = 1.351 Pearson r = 0.691
DR P168S bg
FS WT bg
M130L
FS = 1.331 Pearson r = 0.929
DR M130L bg
FS WT bg
P252L
FS = 1.316 Pearson r = 0.779
DR P252L bg
FS WT bg
C160G
FS = 1.291 Pearson r = 0.9
DR C160G bg
FS WT bg
F103L
FS = 1.286 Pearson r = 0.842
DR F103L bg
FS WT bg
F134L
FS = 1.282 Pearson r = 0.931
DR F134L bg
FS WT bg
N142I
FS = 1.28 Pearson r = 0.895
DR N142I bg
FS WT bg
D33H
FS = 1.275 Pearson r = 0.937
DR D33H bg
FS WT bg
T21I
FS = 1.269 Pearson r = 0.944
DR T21I bg
FS WT bg
P168T
FS = 1.268 Pearson r = 0.819
DR P168T bg
FS WT bg
T199N
FS = 1.263 Pearson r = 0.857
DR T199N bg
FS WT bg
P168Q
FS = 1.26 Pearson r = 0.833
DR P168Q bg
FS WT bg
T196R
FS = 1.257 Pearson r = 0.938
DR T196R bg
FS WT bg
L50P
FS = 1.239 Pearson r = 0.929
DR L50P bg
FS WT bg
0.0 0.5 1.0 1.5

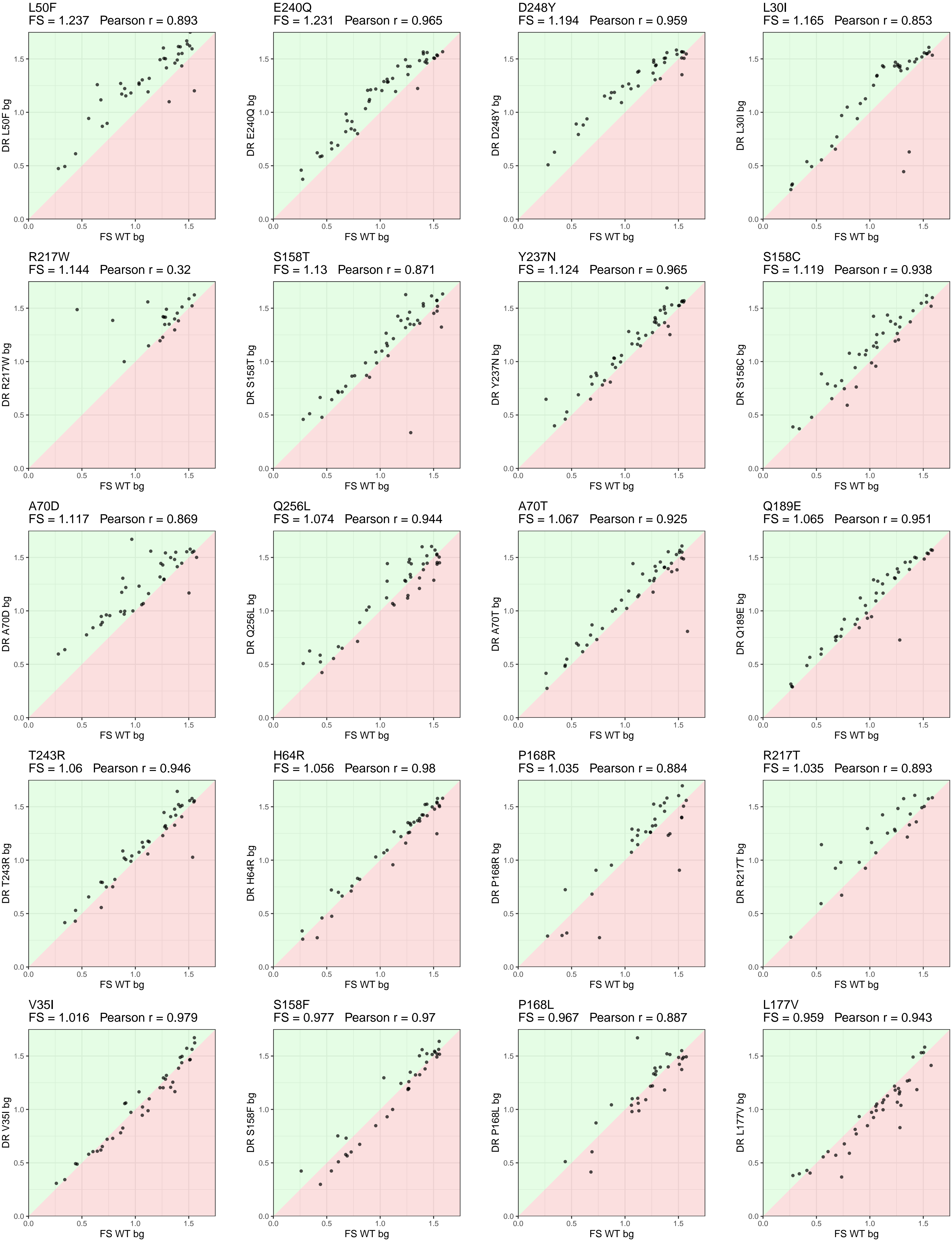

L50F
FS = 1.237 Pearson r = 0.893
DR L50F bg
FS WT bg
0.0 0.5 1.0 1.5
E240Q
FS = 1.231 Pearson r = 0.965
DR E240Q bg
FS WT bg
0.0 0.5 1.0 1.5
D248Y
FS = 1.194 Pearson r = 0.959
DR D248Y bg
FS WT bg
0.0 0.5 1.0 1.5
L30I
FS = 1.165 Pearson r = 0.853
DR L30I bg
FS WT bg
0.0 0.5 1.0 1.5
R217W
FS = 1.144 Pearson r = 0.32
DR R217W bg
FS WT bg
0.0 0.5 1.0 1.5
S158T
FS = 1.13 Pearson r = 0.871
DR S158T bg
FS WT bg
0.0 0.5 1.0 1.5
Y237N
FS = 1.124 Pearson r = 0.965
DR Y237N bg
FS WT bg
0.0 0.5 1.0 1.5
S158C
FS = 1.119 Pearson r = 0.938
DR S158C bg
FS WT bg
0.0 0.5 1.0 1.5
A70D
FS = 1.117 Pearson r = 0.869
DR A70D bg
FS WT bg
0.0 0.5 1.0 1.5
Q256L
FS = 1.074 Pearson r = 0.944
DR Q256L bg
FS WT bg
0.0 0.5 1.0 1.5
A70T
FS = 1.067 Pearson r = 0.925
DR A70T bg
FS WT bg
0.0 0.5 1.0 1.5
Q189E
FS = 1.065 Pearson r = 0.951
DR Q189E bg
FS WT bg
0.0 0.5 1.0 1.5
T243R
FS = 1.06 Pearson r = 0.946
DR T243R bg
FS WT bg
0.0 0.5 1.0 1.5
H64R
FS = 1.056 Pearson r = 0.98
DR H64R bg
FS WT bg
0.0 0.5 1.0 1.5
P168R
FS = 1.035 Pearson r = 0.884
DR P168R bg
FS WT bg
0.0 0.5 1.0 1.5
R217T
FS = 1.035 Pearson r = 0.893
DR R217T bg
FS WT bg
0.0 0.5 1.0 1.5
V35I
FS = 1.016 Pearson r = 0.979
DR V35I bg
FS WT bg
0.0 0.5 1.0 1.5
S158F
FS = 0.977 Pearson r = 0.97
DR S158F bg
FS WT bg
0.0 0.5 1.0 1.5
P168L
FS = 0.967 Pearson r = 0.887
DR P168L bg
FS WT bg
0.0 0.5 1.0 1.5
L177V
FS = 0.959 Pearson r = 0.943
DR L177V bg
FS WT bg
0.0 0.5 1.0 1.5

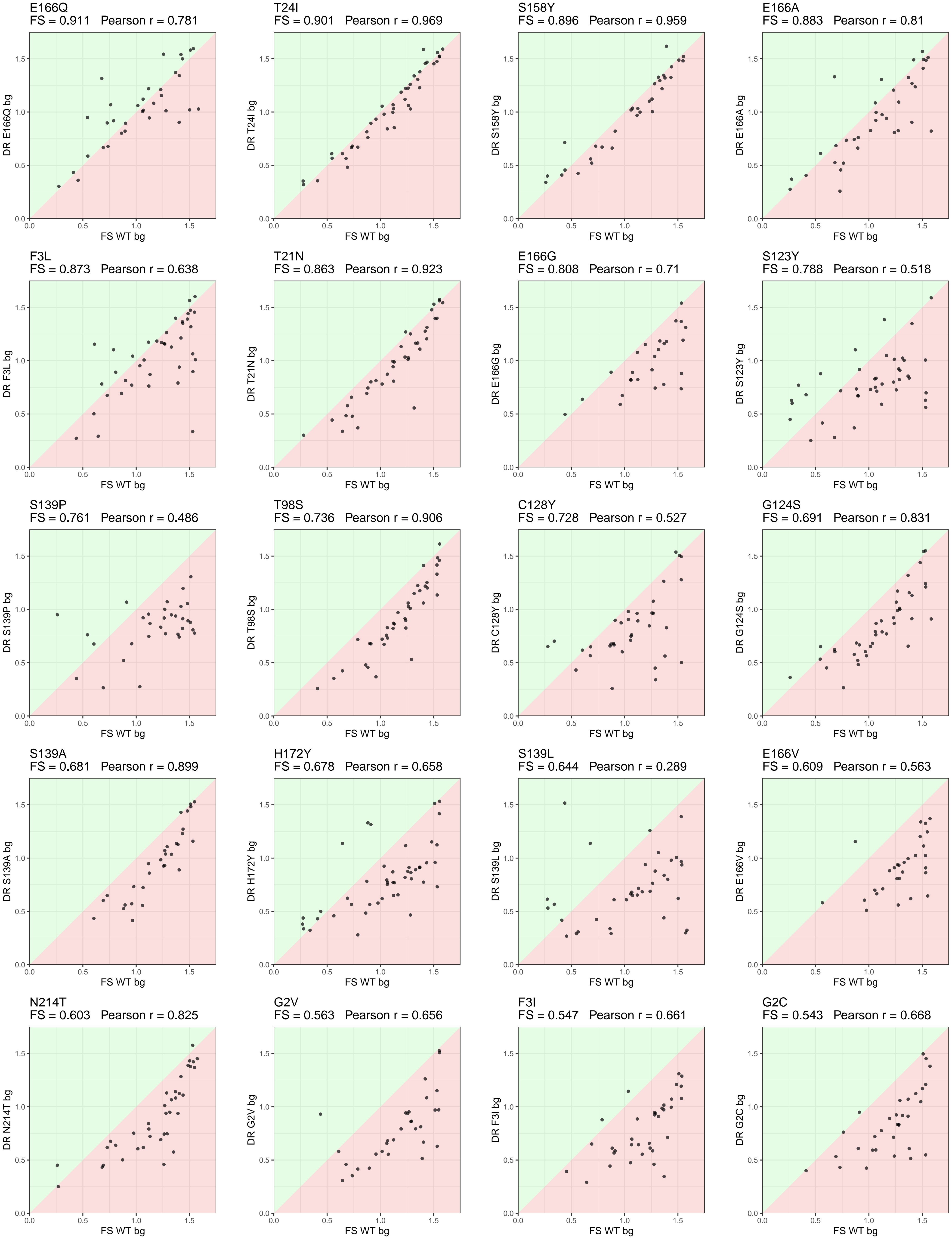

E166Q
FS = 0.911 Pearson r = 0.781
DR E166Q bg
FS WT bg
0.0 0.5 1.0 1.5
0.0 0.5 1.0 1.5

T24I
FS = 0.901 Pearson r = 0.969
DR T24I bg
FS WT bg
0.0 0.5 1.0 1.5
0.0 0.5 1.0 1.5

S158Y
FS = 0.896 Pearson r = 0.959
DR S158Y bg
FS WT bg
0.0 0.5 1.0 1.5
0.0 0.5 1.0 1.5

E166A
FS = 0.883 Pearson r = 0.81
DR E166A bg
FS WT bg
0.0 0.5 1.0 1.5
0.0 0.5 1.0 1.5

F3L
FS = 0.873 Pearson r = 0.638
DR F3L bg
FS WT bg
0.0 0.5 1.0 1.5
0.0 0.5 1.0 1.5

T21N
FS = 0.863 Pearson r = 0.923
DR T21N bg
FS WT bg
0.0 0.5 1.0 1.5
0.0 0.5 1.0 1.5

E166G
FS = 0.808 Pearson r = 0.71
DR E166G bg
FS WT bg
0.0 0.5 1.0 1.5
0.0 0.5 1.0 1.5

S123Y
FS = 0.788 Pearson r = 0.518
DR S123Y bg
FS WT bg
0.0 0.5 1.0 1.5
0.0 0.5 1.0 1.5

S139P
FS = 0.761 Pearson r = 0.486
DR S139P bg
FS WT bg
0.0 0.5 1.0 1.5
0.0 0.5 1.0 1.5

T98S
FS = 0.736 Pearson r = 0.906
DR T98S bg
FS WT bg
0.0 0.5 1.0 1.5
0.0 0.5 1.0 1.5

C128Y
FS = 0.728 Pearson r = 0.527
DR C128Y bg
FS WT bg
0.0 0.5 1.0 1.5
0.0 0.5 1.0 1.5

G124S
FS = 0.691 Pearson r = 0.831
DR G124S bg
FS WT bg
0.0 0.5 1.0 1.5
0.0 0.5 1.0 1.5

S139A
FS = 0.681 Pearson r = 0.899
DR S139A bg
FS WT bg
0.0 0.5 1.0 1.5
0.0 0.5 1.0 1.5

H172Y
FS = 0.678 Pearson r = 0.658
DR H172Y bg
FS WT bg
0.0 0.5 1.0 1.5
0.0 0.5 1.0 1.5

S139L
FS = 0.644 Pearson r = 0.289
DR S139L bg
FS WT bg
0.0 0.5 1.0 1.5
0.0 0.5 1.0 1.5

E166V
FS = 0.609 Pearson r = 0.563
DR E166V bg
FS WT bg
0.0 0.5 1.0 1.5
0.0 0.5 1.0 1.5

N214T
FS = 0.603 Pearson r = 0.825
DR N214T bg
FS WT bg
0.0 0.5 1.0 1.5
0.0 0.5 1.0 1.5

G2V
FS = 0.563 Pearson r = 0.656
DR G2V bg
FS WT bg
0.0 0.5 1.0 1.5
0.0 0.5 1.0 1.5

F3I
FS = 0.547 Pearson r = 0.661
DR F3I bg
FS WT bg
0.0 0.5 1.0 1.5
0.0 0.5 1.0 1.5

G2C
FS = 0.543 Pearson r = 0.668
DR G2C bg
FS WT bg
0.0 0.5 1.0 1.5
0.0 0.5 1.0 1.5

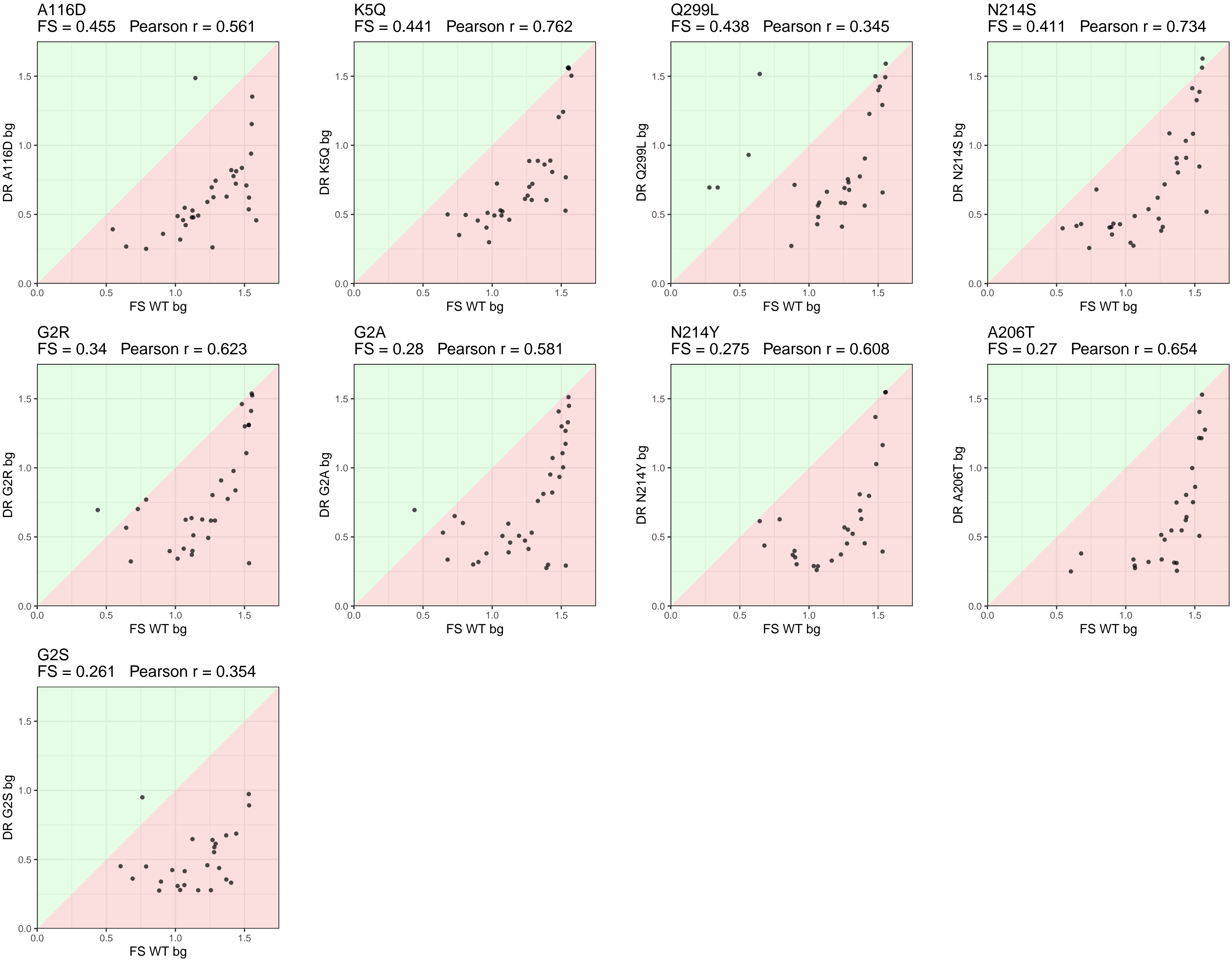

A116D
FS = 0.455 Pearson r = 0.561
DR A116D bg
FS WT bg
0.0 0.5 1.0 1.5
0.0 0.5 1.0 1.5

K5Q
FS = 0.441 Pearson r = 0.762
DR K5Q bg
FS WT bg
0.0 0.5 1.0 1.5
0.0 0.5 1.0 1.5

Q299L
FS = 0.438 Pearson r = 0.345
DR Q299L bg
FS WT bg
0.0 0.5 1.0 1.5
0.0 0.5 1.0 1.5

N214S
FS = 0.411 Pearson r = 0.734
DR N214S bg
FS WT bg
0.0 0.5 1.0 1.5
0.0 0.5 1.0 1.5

G2R
FS = 0.34 Pearson r = 0.623
DR G2R bg
FS WT bg
0.0 0.5 1.0 1.5
0.0 0.5 1.0 1.5

G2A
FS = 0.28 Pearson r = 0.581
DR G2A bg
FS WT bg
0.0 0.5 1.0 1.5
0.0 0.5 1.0 1.5

N214Y
FS = 0.275 Pearson r = 0.608
DR N214Y bg
FS WT bg
0.0 0.5 1.0 1.5
0.0 0.5 1.0 1.5

A206T
FS = 0.27 Pearson r = 0.654
DR A206T bg
FS WT bg
0.0 0.5 1.0 1.5
0.0 0.5 1.0 1.5

G2S
FS = 0.261 Pearson r = 0.354
DR G2S bg
FS WT bg
0.0 0.5 1.0 1.5
0.0 0.5 1.0 1.5
