## Supplemental Figure 2 for "A largely predictable resistance landscape for SARS-CoV-2 main protease"

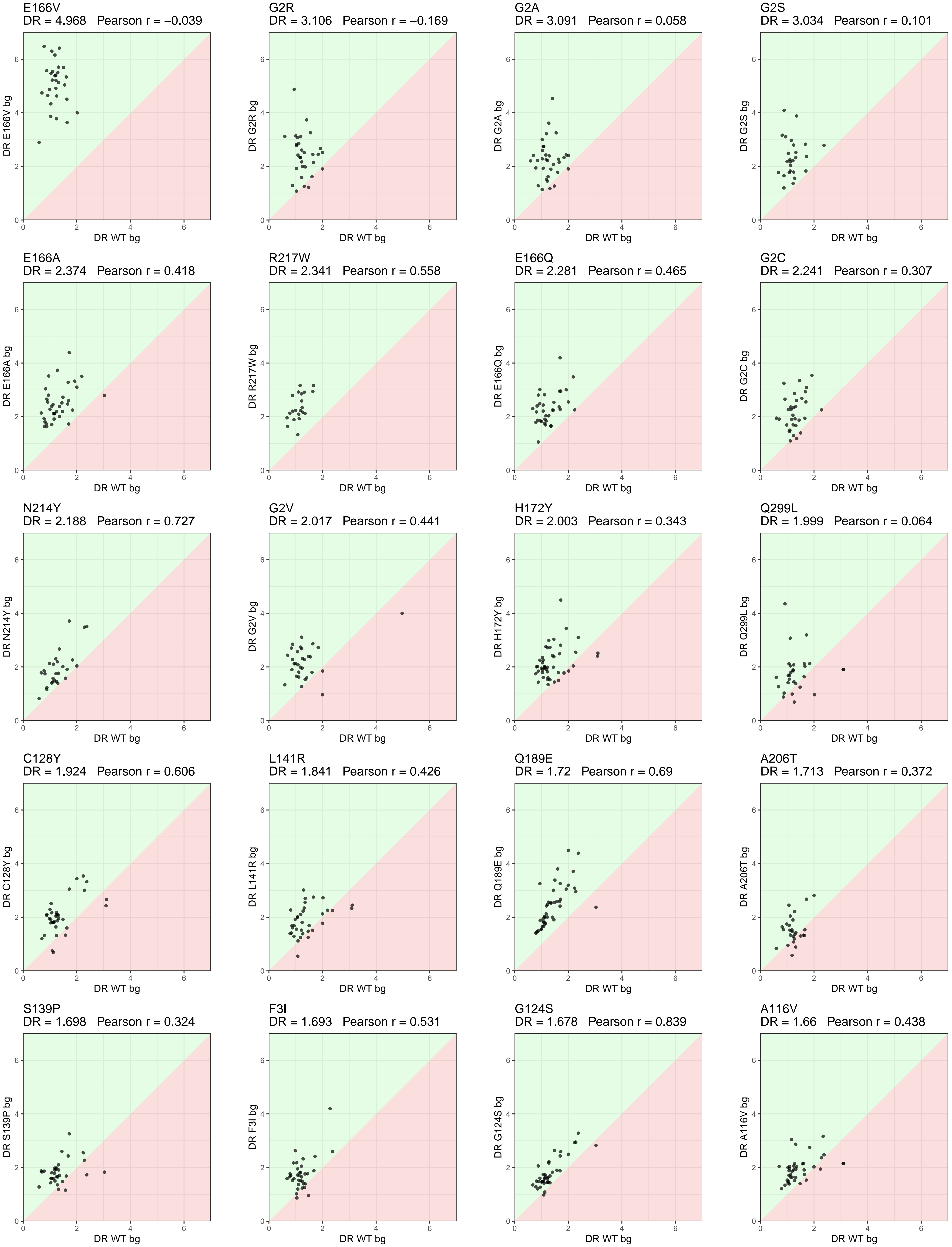

E166V
DR = 4.968 Pearson r = −0.039
DR E166V bg
DR WT bg
G2R
DR = 3.106 Pearson r = −0.169
DR G2R bg
DR WT bg
G2A
DR = 3.091 Pearson r = 0.058
DR G2A bg
DR WT bg
G2S
DR = 3.034 Pearson r = 0.101
DR G2S bg
DR WT bg
E166A
DR = 2.374 Pearson r = 0.418
DR E166A bg
DR WT bg
R217W
DR = 2.341 Pearson r = 0.558
DR R217W bg
DR WT bg
E166Q
DR = 2.281 Pearson r = 0.465
DR E166Q bg
DR WT bg
G2C
DR = 2.241 Pearson r = 0.307
DR G2C bg
DR WT bg
N214Y
DR = 2.188 Pearson r = 0.727
DR N214Y bg
DR WT bg
G2V
DR = 2.017 Pearson r = 0.441
DR G2V bg
DR WT bg
H172Y
DR = 2.003 Pearson r = 0.343
DR H172Y bg
DR WT bg
Q299L
DR = 1.999 Pearson r = 0.064
DR Q299L bg
DR WT bg
C128Y
DR = 1.924 Pearson r = 0.606
DR C128Y bg
DR WT bg
L141R
DR = 1.841 Pearson r = 0.426
DR L141R bg
DR WT bg
Q189E
DR = 1.72 Pearson r = 0.69
DR Q189E bg
DR WT bg
A206T
DR = 1.713 Pearson r = 0.372
DR A206T bg
DR WT bg
S139P
DR = 1.698 Pearson r = 0.324
DR S139P bg
DR WT bg
F3I
DR = 1.693 Pearson r = 0.531
DR F3I bg
DR WT bg
G124S
DR = 1.678 Pearson r = 0.839
DR G124S bg
DR WT bg
A116V
DR = 1.66 Pearson r = 0.438
DR A116V bg
DR WT bg

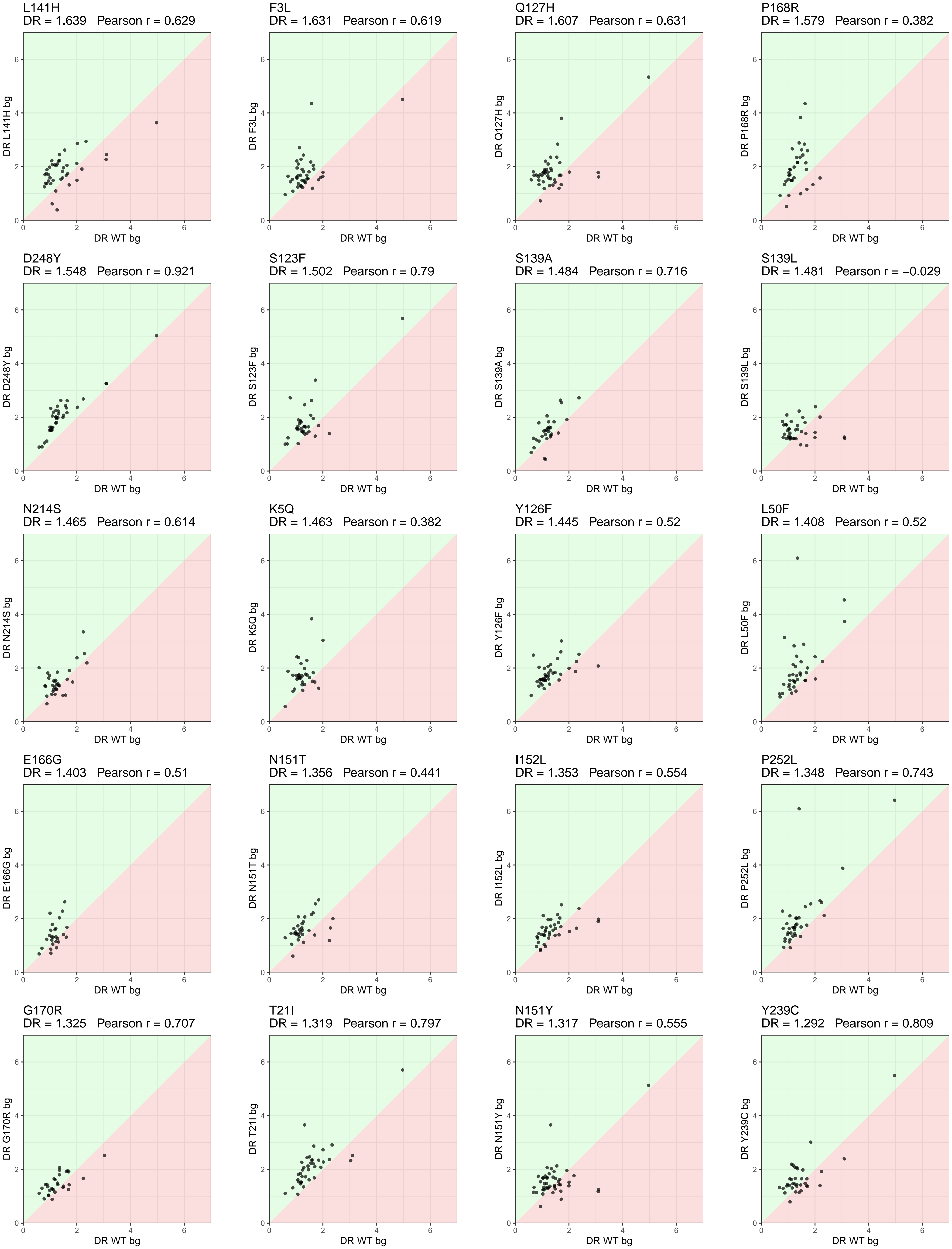

L141H
DR = 1.639 Pearson r = 0.629
DR L141H bg
DR WT bg
F3L
DR = 1.631 Pearson r = 0.619
DR F3L bg
DR WT bg
Q127H
DR = 1.607 Pearson r = 0.631
DR Q127H bg
DR WT bg
P168R
DR = 1.579 Pearson r = 0.382
DR P168R bg
DR WT bg
D248Y
DR = 1.548 Pearson r = 0.921
DR D248Y bg
DR WT bg
S123F
DR = 1.502 Pearson r = 0.79
DR S123F bg
DR WT bg
S139A
DR = 1.484 Pearson r = 0.716
DR S139A bg
DR WT bg
S139L
DR = 1.481 Pearson r = −0.029
DR S139L bg
DR WT bg
N214S
DR = 1.465 Pearson r = 0.614
DR N214S bg
DR WT bg
K5Q
DR = 1.463 Pearson r = 0.382
DR K5Q bg
DR WT bg
Y126F
DR = 1.445 Pearson r = 0.52
DR Y126F bg
DR WT bg
L50F
DR = 1.408 Pearson r = 0.52
DR L50F bg
DR WT bg
E166G
DR = 1.403 Pearson r = 0.51
DR E166G bg
DR WT bg
N151T
DR = 1.356 Pearson r = 0.441
DR N151T bg
DR WT bg
I152L
DR = 1.353 Pearson r = 0.554
DR I152L bg
DR WT bg
P252L
DR = 1.348 Pearson r = 0.743
DR P252L bg
DR WT bg
G170R
DR = 1.325 Pearson r = 0.707
DR G170R bg
DR WT bg
T21I
DR = 1.319 Pearson r = 0.797
DR T21I bg
DR WT bg
N151Y
DR = 1.317 Pearson r = 0.555
DR N151Y bg
DR WT bg
Y239C
DR = 1.292 Pearson r = 0.809
DR Y239C bg
DR WT bg

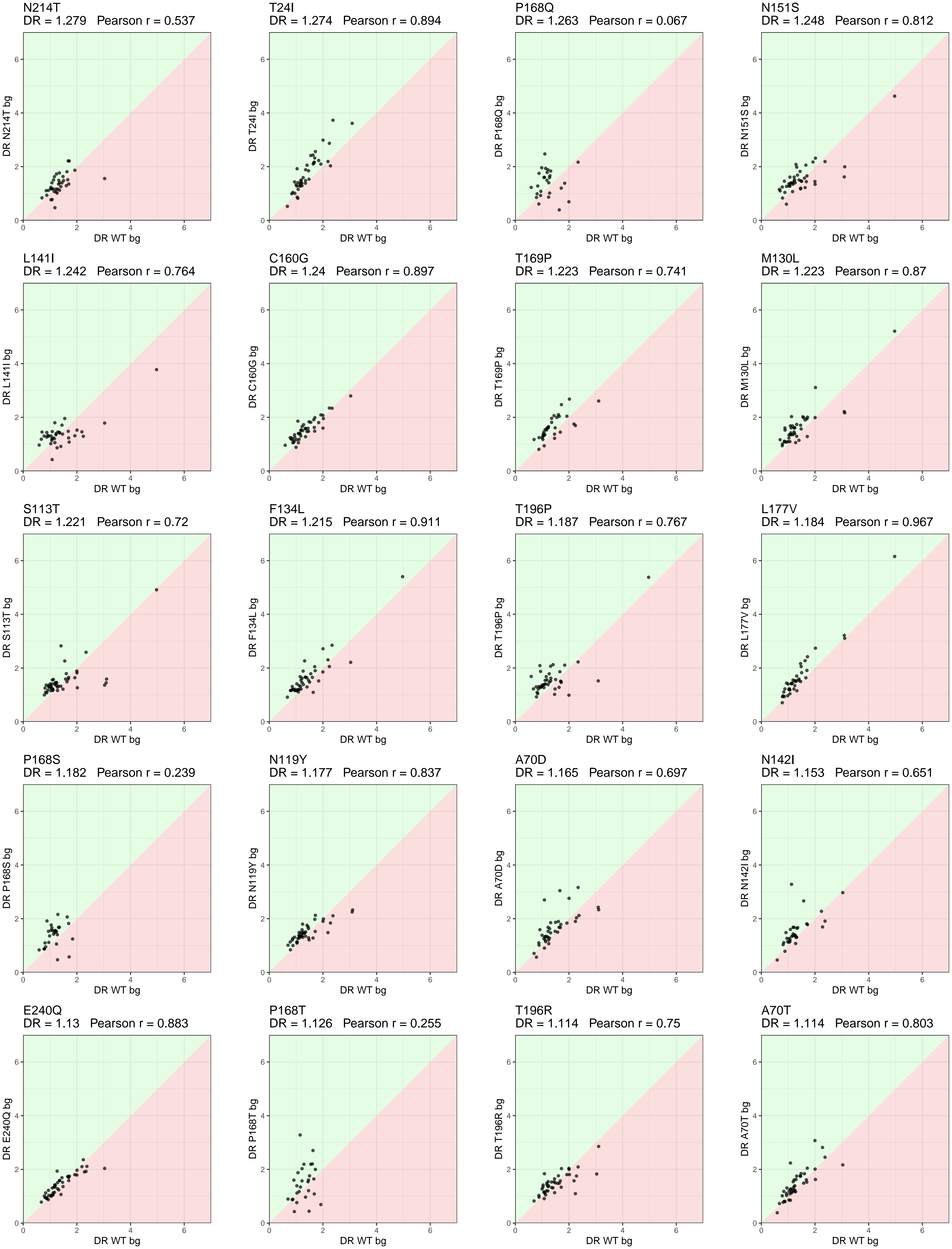

N214T
DR = 1.279 Pearson r = 0.537
DR N214T bg
DR WT bg
0 2 4 6
0 2 4 6

T24I
DR = 1.274 Pearson r = 0.894
DR T24I bg
DR WT bg
0 2 4 6
0 2 4 6

P168Q
DR = 1.263 Pearson r = 0.067
DR P168Q bg
DR WT bg
0 2 4 6
0 2 4 6

N151S
DR = 1.248 Pearson r = 0.812
DR N151S bg
DR WT bg
0 2 4 6
0 2 4 6

L141I
DR = 1.242 Pearson r = 0.764
DR L141I bg
DR WT bg
0 2 4 6
0 2 4 6

C160G
DR = 1.24 Pearson r = 0.897
DR C160G bg
DR WT bg
0 2 4 6
0 2 4 6

T169P
DR = 1.223 Pearson r = 0.741
DR T169P bg
DR WT bg
0 2 4 6
0 2 4 6

M130L
DR = 1.223 Pearson r = 0.87
DR M130L bg
DR WT bg
0 2 4 6
0 2 4 6

S113T
DR = 1.221 Pearson r = 0.72
DR S113T bg
DR WT bg
0 2 4 6
0 2 4 6

F134L
DR = 1.215 Pearson r = 0.911
DR F134L bg
DR WT bg
0 2 4 6
0 2 4 6

T196P
DR = 1.187 Pearson r = 0.767
DR T196P bg
DR WT bg
0 2 4 6
0 2 4 6

L177V
DR = 1.184 Pearson r = 0.967
DR L177V bg
DR WT bg
0 2 4 6
0 2 4 6

P168S
DR = 1.182 Pearson r = 0.239
DR P168S bg
DR WT bg
0 2 4 6
0 2 4 6

N119Y
DR = 1.177 Pearson r = 0.837
DR N119Y bg
DR WT bg
0 2 4 6
0 2 4 6

A70D
DR = 1.165 Pearson r = 0.697
DR A70D bg
DR WT bg
0 2 4 6
0 2 4 6

N142I
DR = 1.153 Pearson r = 0.651
DR N142I bg
DR WT bg
0 2 4 6
0 2 4 6

E240Q
DR = 1.13 Pearson r = 0.883
DR E240Q bg
DR WT bg
0 2 4 6
0 2 4 6

P168T
DR = 1.126 Pearson r = 0.255
DR P168T bg
DR WT bg
0 2 4 6
0 2 4 6

T196R
DR = 1.114 Pearson r = 0.75
DR T196R bg
DR WT bg
0 2 4 6
0 2 4 6

A70T
DR = 1.114 Pearson r = 0.803
DR A70T bg
DR WT bg
0 2 4 6
0 2 4 6

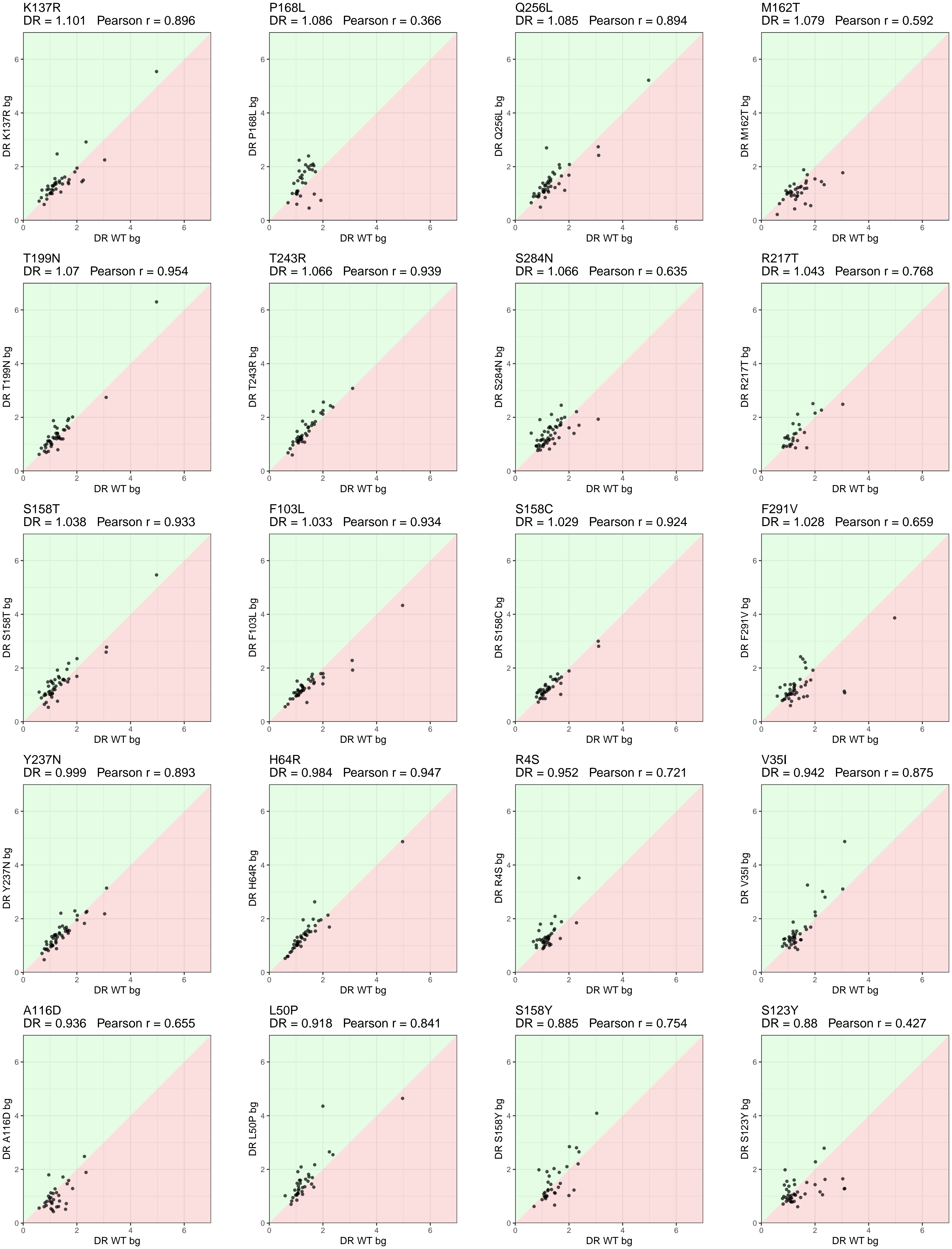

K137R
DR = 1.101 Pearson r = 0.896
DR K137R bg
DR WT bg
P168L
DR = 1.086 Pearson r = 0.366
DR P168L bg
DR WT bg
Q256L
DR = 1.085 Pearson r = 0.894
DR Q256L bg
DR WT bg
M162T
DR = 1.079 Pearson r = 0.592
DR M162T bg
DR WT bg
T199N
DR = 1.07 Pearson r = 0.954
DR T199N bg
DR WT bg
T243R
DR = 1.066 Pearson r = 0.939
DR T243R bg
DR WT bg
S284N
DR = 1.066 Pearson r = 0.635
DR S284N bg
DR WT bg
R217T
DR = 1.043 Pearson r = 0.768
DR R217T bg
DR WT bg
S158T
DR = 1.038 Pearson r = 0.933
DR S158T bg
DR WT bg
F103L
DR = 1.033 Pearson r = 0.934
DR F103L bg
DR WT bg
S158C
DR = 1.029 Pearson r = 0.924
DR S158C bg
DR WT bg
F291V
DR = 1.028 Pearson r = 0.659
DR F291V bg
DR WT bg
Y237N
DR = 0.999 Pearson r = 0.893
DR Y237N bg
DR WT bg
H64R
DR = 0.984 Pearson r = 0.947
DR H64R bg
DR WT bg
R4S
DR = 0.952 Pearson r = 0.721
DR R4S bg
DR WT bg
V35I
DR = 0.942 Pearson r = 0.875
DR V35I bg
DR WT bg
A116D
DR = 0.936 Pearson r = 0.655
DR A116D bg
DR WT bg
L50P
DR = 0.918 Pearson r = 0.841
DR L50P bg
DR WT bg
S158Y
DR = 0.885 Pearson r = 0.754
DR S158Y bg
DR WT bg
S123Y
DR = 0.88 Pearson r = 0.427
DR S123Y bg
DR WT bg

S158F
DR = 0.878 Pearson r = 0.872

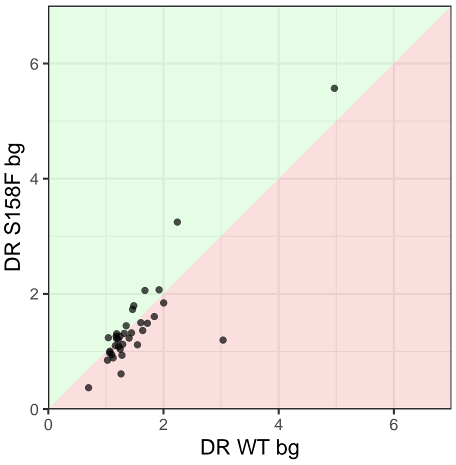


G15V
DR = 0.859 Pearson r = 0.652

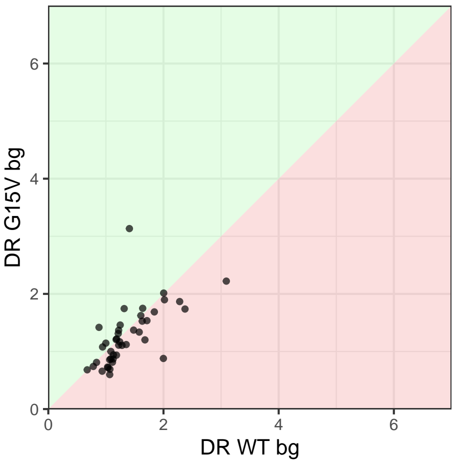


T98S
DR = 0.837 Pearson r = 0.915

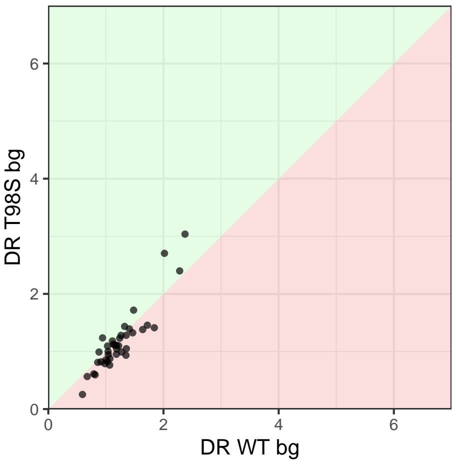


L30I
DR = 0.813 Pearson r = 0.926

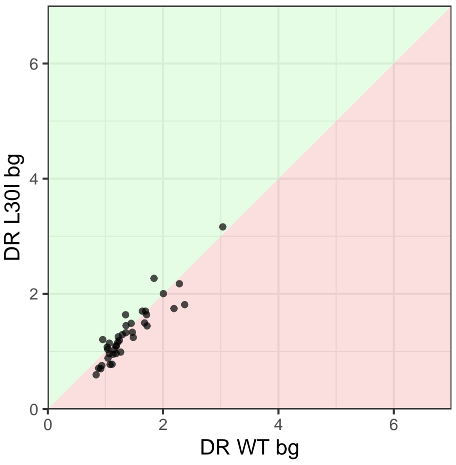


T21N
DR = 0.79 Pearson r = 0.731

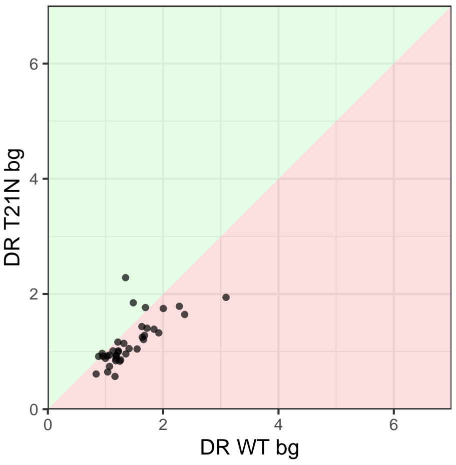


D33H
DR = 0.781 Pearson r = 0.948

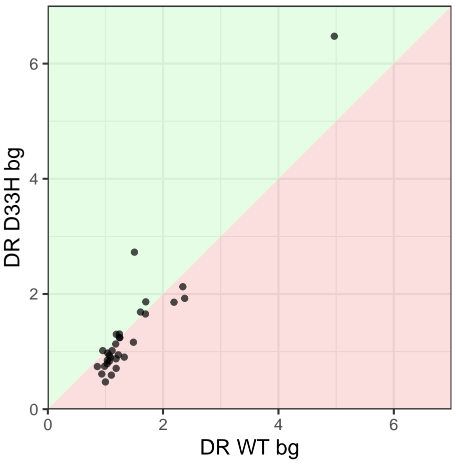


D34G
DR = 0.699 Pearson r = 0.909

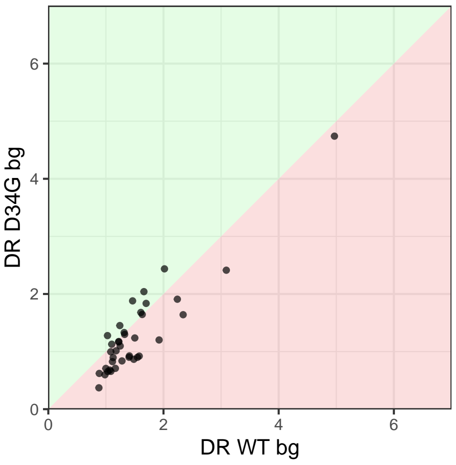


D33Y
DR = 0.676 Pearson r = 0.748

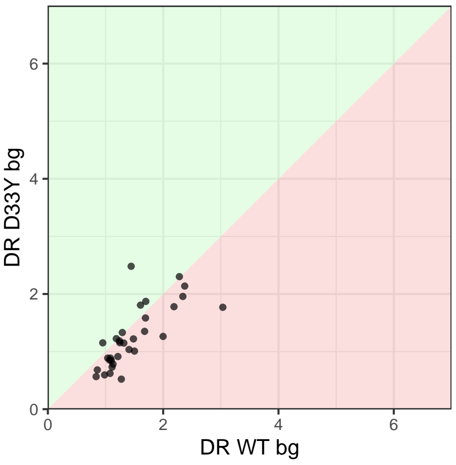


D33V
DR = 0.594 Pearson r = 0.782

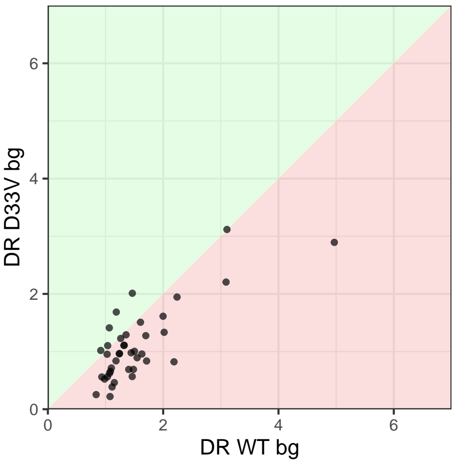
